# Biological timing and ageing differentially influence metabolic biomarkers and functional responses to acute exercise

**DOI:** 10.64898/2026.12.04.771455

**Authors:** Stuart J. Hesketh, Ismat J. Talukder, Rojan Pakka, Amy R. Crisp, Akshay Singh, Yashoda Adhikari, Sophie Bradbury

## Abstract

**Background/Objectives:** Exercise timing may represent an additional dimension of personalised exercise prescription; however, whether superior physical performance coincides with enhanced biochemical responsiveness to exercise remains unclear, particularly during ageing. This study investigated the independent and interactive influences of time-of-day and ageing on functional performance and salivary biochemical responses to acute exercise.

**Methods:** Twelve young (27.7 ± 2.6 years) and nine older (68.1 ± 2.6 years) adults completed seven days of actigraphy, baseline diurnal endocrine profiling, and morning (08:00h) and evening (18:00h) exercise trials in a randomised, counterbalanced crossover design. Participants completed 30min of cycling at 70% of age-predicted maximal heart rate. Sit-to-stand, handgrip strength and Y-Balance performance were assessed before and after exercise. Salivary cortisol, melatonin, BDNF, IL-6, SIRT1 and AKT1 concentrations were quantified before, immediately after, and 1 h post-exercise.

**Results:** Older adults exhibited earlier habitual sleep timing and altered diurnal endocrine profiles. Functional performance was superior during evening testing (all p<0.001), whilst sit-to-stand and Y-Balance performance improved following exercise in older adults only. Cortisol and melatonin exhibited pronounced time-of-day differences (both p<0.001). Older adults exhibited higher IL-6 and lower SIRT1 and AKT1 concentrations (all p<0.001). Age-dependent temporal responses were identified for SIRT1 (p=0.008) and AKT1 (p=0.022), with SIRT1 increasing significantly following exercise in young adults only.

**Conclusions:** Superior evening functional performance did not coincide with consistently enhanced biochemical responsiveness to exercise. Ageing was associated with a distinct salivary biochemical profile, highlighting SIRT1 and AKT1 as potential novel, non-invasive biomarkers for exercise and ageing research, warranting further validation.

## Introduction

Ageing is accompanied by progressive declines in physical function and metabolic regulation, increasing the risk of frailty, metabolic disease, and loss of functional independence (Cruz-Jentoft et al. 2019; López-Otín et al. 2023). Reductions in muscular strength, postural control and mobility can coincide with alterations in mitochondrial function, protein homeostasis, and inflammatory and metabolic signalling, compromising physiological resilience (Ferrucci and Fabbri 2018; López-Otín et al. 2023). Regular exercise represents an effective intervention for attenuating these changes and improving physical function, metabolic health, and quality of life (Bente Klarlund Pedersen and Saltin 2015; Izquierdo et al. 2021). However, interindividual variability in exercise responsiveness highlights the importance of personalised exercise prescription. Beyond conventional considerations of frequency, intensity, duration, and modality, exercise timing may represent an additional dimension through which physiological and therapeutic benefits could be optimised.

The circadian system coordinates the temporal organisation of behavioural, endocrine, and metabolic processes (Panda 2016; Allada and Bass 2021). Muscular strength, power, and endurance capacity exhibit diurnal variation, with superior performance frequently observed during the late afternoon or early evening (Knaier et al. 2022; Grgic 2026; Hesketh and Esser 2024; Singh et al. 2026). Conversely, exercise can modify circadian regulation and metabolic signalling with tissue-specific molecular responses in a time-dependent manner (Sato et al. 2019; Ezagouri et al. 2019; Youngstedt et al. 2019). Human investigations have similarly identified timing dependent metabolic responses to acute exercise and exercise training (Kim et al. 2015; Mancilla et al. 2021; Savikj et al. 2019). Nevertheless, evidence supporting a universally advantageous exercise time for improving health or physical performance remains inconsistent (Janssen et al. 2022; Bruggisser et al. 2023; Dighriri et al. 2024). Whether superior physical performance coincides with enhanced biochemical responsiveness to exercise therefore remains unclear, particularly during ageing.

Ageing modifies the temporal organisation of physiology, including habitual sleep–wake timing, endocrine secretion, and molecular circadian regulation (Duffy et al. 2015; Wolff et al. 2023). Using 48-h transcriptomic profiling across six tissues in young, aged and old male mice, we previously demonstrated extensive age-associated remodelling of circadian transcriptional output, including reductions in rhythmic gene expression and increased temporal variability (Wolff et al. 2023). In humans, age-associated alterations in diurnal cortisol and melatonin profiles have similarly been reported (Heaney et al. 2012; Miller et al. 2016; Zhou et al. 2003). Both hormones are responsive to exercise; as Marrin et al. (2011) demonstrated timing-dependent salivary melatonin responses following 30 min of cycling, whilst VanBruggen et al. (2011) identified intensity dependent increases in salivary cortisol. Given the influence of habitual sleep timing and endocrine regulation on hormone concentrations, exercise performed at equivalent clock times may occur within different physiological contexts in young and older adults. Therefore characterising habitual sleep behaviour alongside baseline diurnal endocrine profiles may facilitate interpretation of age- and timing-dependent responses to exercise.

Saliva contains a diverse array of hormones, metabolites, and proteins originating from systemic and local physiological processes (Chiappin et al. 2007; Cuevas-Córdoba and Santiago-García 2014). Whilst salivary cortisol and melatonin are established biomarkers of endocrine regulation, stress, and biological timing (Hellhammer et al. 2009; Benloucif et al. 2008), applications in exercise physiology increasingly encompass inflammatory, immunological, and biochemical responses (Neves et al. 2023). Non-invasive collection facilitates repeated sampling across the day and throughout exercise recovery, reducing the burden associated with venepuncture. Although salivary concentrations do not necessarily reflect circulating concentrations, advances in analytical techniques provide opportunities to investigate previously underexplored biomarkers (Barros et al. 2024; Constantin et al. 2025). Within the emerging field of chrono-exercise medicine (Hesketh 2026), validating salivary biomarkers of temporal physiology and exercise responsiveness may extend the accessibility and translational utility of biologically informed exercise prescription, particularly in older populations.

Beyond endocrine regulation, brain-derived neurotrophic factor (BDNF) and interleukin-6 (IL-6) represent exercise responsive molecules implicated in neuroplasticity and inflammatory and metabolic regulation, processes subject to age-associated alterations (Bente K Pedersen and Febbraio 2008; Ferrucci and Fabbri 2018; Máderová et al. 2019). Furthermore, our previous observations of age- and tissue-dependent temporal transcriptional remodelling in mice provide a biological rationale for investigating candidate proteins associated with metabolic regulation and cellular adaptation in humans (Wolff et al. 2023). These include sirtuin 1 (SIRT1), an NAD^+^-dependent deacetylase regulating metabolic homeostasis, cellular stress responses, and circadian function (Nakahata et al. 2008; Covarrubias et al. 2021), and protein kinase B alpha (AKT1), a central component of PI3K–AKT signalling regulating cellular growth, glucose metabolism, and protein synthesis (Manning and Toker 2017). Both proteins are implicated in exercise mediated adaptation and age-associated alterations in metabolic regulation (Fry et al. 2011; Juan et al. 2023). Although murine tissue-specific transcriptional regulation cannot be directly extrapolated to human salivary protein concentrations, exploratory quantification of SIRT1 and AKT1 alongside established exercise-responsive biomarkers may facilitate the identification of novel, non-invasive biomarkers relevant to exercise and ageing.

The aim of the present study was to investigate the independent and interactive influences of time-of-day and ageing on functional performance and salivary biochemical responses to acute aerobic exercise. Habitual sleep behaviour and baseline diurnal cortisol and melatonin profiles were characterised alongside functional and biochemical assessments before and after morning and evening exercise in young and older adults. It was hypothesised that functional performance would be superior during evening testing and that ageing would modify biochemical responsiveness to exercise. Given their poorly characterised physiological significance in saliva, SIRT1 and AKT1 responses, alongside associations between biochemical and functional responses, were investigated on an exploratory basis.

## Methods

### Participants

Twenty-one healthy adults volunteered to participate in this study, comprising 12 young adults (18–40 years) and 9 older adults (≥65 years). Participant characteristics are presented in Table 1. The groups were comparable in sex distribution, and all participants were recreationally active. Participants were excluded if they had a history of diagnosed cardiovascular, metabolic, neurological, or sleep disorders, were current smokers, had sustained a lower-limb musculoskeletal injury within the preceding six months, or were taking medications known to influence sleep, neuromuscular function, cardiovascular responses, or circadian rhythms. Individuals who had undertaken shift work within the previous three months or travelled across more than two time zones within four weeks of testing were also excluded. Habitual caffeine intake was assessed using a validated caffeine consumption questionnaire (Shohet and Landrum 2001), and individuals reporting a daily intake exceeding 150 mg·day^-1^ were excluded. Female participants using hormonal contraceptives were excluded in accordance with current recommendations to minimise the influence of exogenous hormones on circadian and endocrine responses (Elliott-Sale et al. 2021).

**Table 1.** Participant characteristics and habitual sleep behaviour in young and older adults.

| **Characteristic** | **Young (n = 12)** | **Older (n = 9)** | **p-value** |
|---|---|---|---|
| Age (years) | 27.7 ± 2.6 | 68.1 ± 2.6 | <0.001 |
| Sex (male/female) | 9/3 | 7/2 | — |
| Height (cm) | 177.9 ± 5.3 | 176.1 ± 7.7 | 0.549 |
| Body mass (kg) | 75.0 ± 7.6 | 75.3 ± 8.1 | 0.919 |
| CMQ score | 32.2 ± 7.3 | 33.4 ± 7.1 | 0.693 |
| Habitual caffeine intake (mg·day<sup>-1</sup>) | 111.8 ± 30.9 | 107.4 ± 31.1 | 0.757 |
| Habitual sleep duration (h) | 7.03 ± 0.74 | 6.80 ± 0.65 | 0.474 |
| Habitual sleep midpoint (hh:mm) | 03:01 ± 01:01 | 01:16 ± 00:53 | <0.001 |
| Trial order (AM first/PM first) | 6/6 | 5/4 | — |

Data are presented as mean ± SD or participant counts, as appropriate. Between-group comparisons of continuous variables were performed using Welch's independent-samples t-tests. Habitual sleep duration and sleep midpoint were calculated from seven consecutive days of wrist-worn actigraphy and averaged at the participant level prior to statistical analysis. CMQ, Composite Morningness Questionnaire.

Habitual sleep-wake behaviour was monitored for seven consecutive days before experimental testing using wrist-worn actigraphy (Fitbit Inspire 3, Fitbit Inc., USA), previously validated for sleep assessment (Park et al. 2024; Stucky et al. 2021; Haghayegh et al. 2019). Chronotype was assessed using the Composite Morningness Questionnaire (CMQ) (Shahid et al. 2011), and participants classified as definite morning or definite evening types were excluded to minimise chronotype-related variability as done previously (Singh et al. 2026; Hesketh et al. 2026; Hesketh et al. 2026). Participants were additionally required to demonstrate stable sleep behaviour, defined as <1 h variation in sleep midpoint across the seven-day monitoring period. All participants provided written informed consent prior to participation. The study was approved by the University of Lancashire Research Ethics Committee (Approval: HEALTH 01264), and all procedures were conducted in accordance with the Declaration of Helsinki.

### Experimental design

A randomised, counterbalanced crossover design was employed. Each participant completed two experimental trials involving an identical bout of exercise performed either in the morning (08:00 h) or evening (18:00 h). The order of morning and evening trials was determined using a computer generated randomisation schedule, with trials separated by a minimum washout period of 48 h. Following seven days of baseline sleep-wake monitoring, participants completed a circadian profiling day before the experimental trials (Figure 1). Saliva samples were collected at four time points (08:00, 12:00, 16:00 and 20:00 h) to characterise individual diurnal cortisol and melatonin profiles. Participants were instructed to avoid strenuous exercise, alcohol, and caffeine for 24 h before each laboratory visit and throughout the circadian profiling day. They were also asked to maintain habitual sleep-wake schedules throughout the study and to replicate dietary intake before each experimental trial. These data were used to characterise individual diurnal endocrine profiles in salivary cortisol and melatonin.

**Figure 1.**
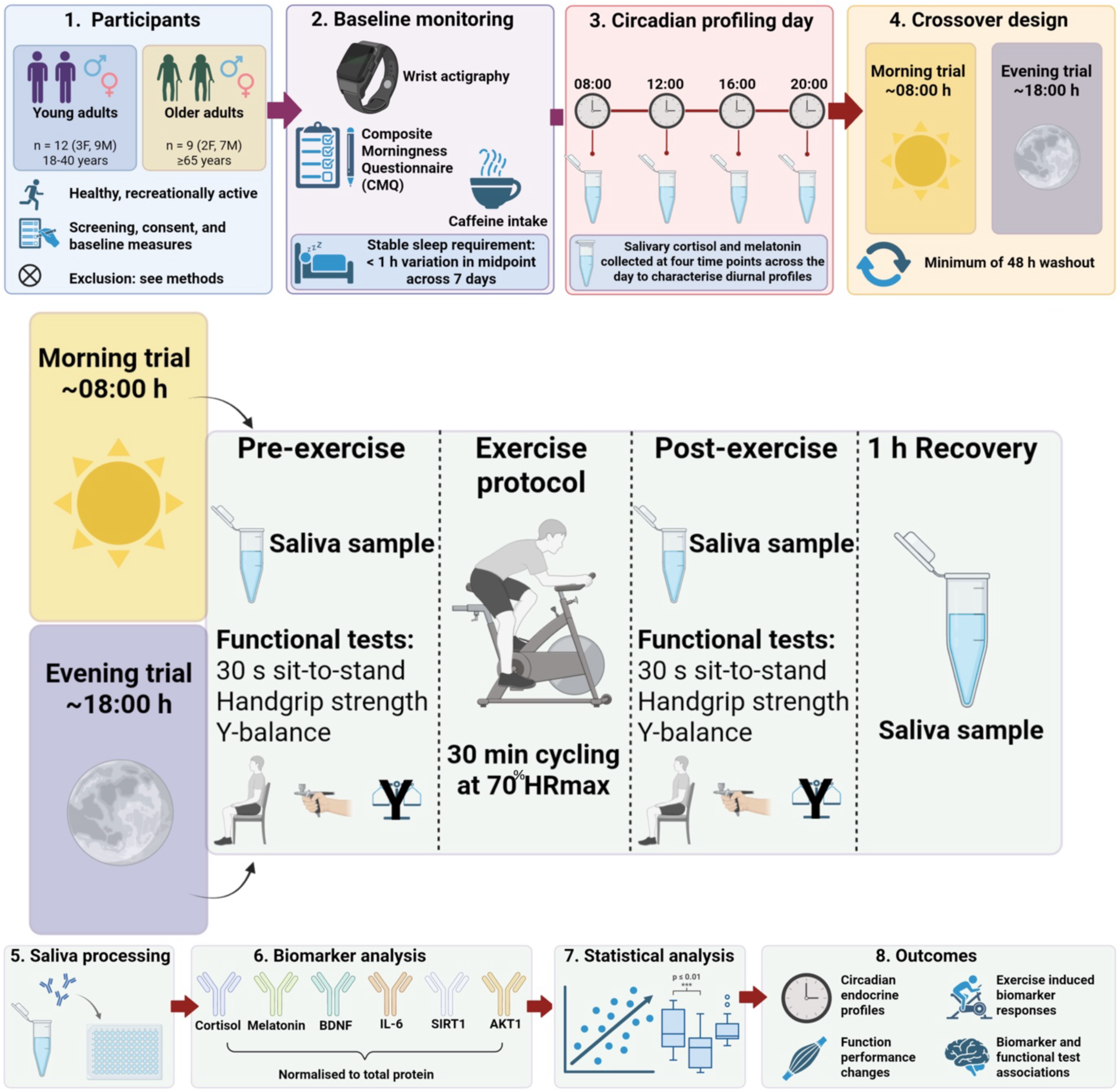
Overview of the experimental design, exercise protocol, and biochemical and functional assessments. Healthy, recreationally active young (n = 12) and older (n = 9) adults completed seven days of wrist-worn actigraphy to characterise habitual sleep–wake behaviour, alongside assessments of chronotype and habitual caffeine intake. Baseline diurnal endocrine profiles were characterised through serial saliva collection at 08:00, 12:00, 16:00, and 20:00 h. Participants subsequently completed morning (08:00 h) and evening (18:00 h) exercise trials in a randomised, counterbalanced crossover design, separated by a minimum washout period of 48 h. Each trial comprised 30 min of cycling at 70 % of age predicted maximal heart rate (HRmax). Functional performance (30-s sit-to-stand, handgrip strength, and Y-Balance Test) was assessed immediately before and after exercise, with saliva samples collected before, immediately after, and 1 h post-exercise. Salivary cortisol, melatonin, brain-derived neurotrophic factor (BDNF), interleukin-6 (IL-6), sirtuin 1 (SIRT1), and protein kinase B alpha (AKT1) concentrations were quantified using enzyme-linked immunosorbent assays (ELISAs). Biomarker concentrations obtained during exercise trials were normalised to total salivary protein content. Statistical analyses examined the independent and interactive influences of age, exercise timing, and sampling or assessment time, alongside exploratory associations between acute biochemical and functional responses.

### Exercise protocol

All exercise trials were performed on a commercially available air-braked cycle ergometer (Wattbike Ltd., Nottingham, UK). Individual bike setup, including saddle height, handlebar position, and crank configuration, was standardised during the first visit and replicated for all subsequent trials. Laboratory temperature (19 ± 3 °C) and relative humidity (62 ± 5%) were recorded and maintained within a consistent range throughout the study.

Participants attended the laboratory at either 08:00 h or 18:00 h according to their randomised trial allocation. Each session commenced with a standardised warm-up consisting of 5 min of cycling at a self-selected moderate intensity (rating of perceived exertion [RPE] 11–13), followed by 1 min of passive recovery. Participants subsequently completed 30 min of continuous cycling at an intensity corresponding to 70 % of age-predicted maximal heart rate (220 − age) (Robergs and Landwehr 2002). Heart rate was continuously monitored using a chest-mounted monitor (Polar H10, Polar Electro, Finland), and ergometer resistance (air-brake level and magnetic resistance) was adjusted throughout the exercise bout to maintain the prescribed target heart rate. Perceived exertion was assessed using the Borg 6–20 scale (Borg 1982) at regular intervals during each exercise trial and immediately following each exercise bout. Visual feedback was restricted to elapsed time and cadence, with power output and distance concealed to minimise performance bias between trials. Power output (W), cadence (rpm) and distance travelled (km) were recorded throughout each exercise bout.

### Functional assessments

Functional performance assessments relevant to healthy ageing (Cruz-Jentoft et al. 2019) were conducted immediately before and after exercise during each trial. Assessments comprised the 30-s sit-to-stand test (Jones et al. 1999), maximal handgrip strength (Bohannon 2019), and the Y-Balance Test to evaluate dynamic lower-limb balance and postural control (Sipe et al. 2019; Plisky et al. 2009). Standardised instructions and demonstrations were provided, and all participants were familiarised with the testing procedures prior to data collection.

The 30-s sit-to-stand test was performed once at each assessment point, with the total number of completed repetitions recorded. Maximal handgrip strength was assessed using a calibrated hand dynamometer (Takei Scientific Instruments, Niigata, Japan). Three maximal contractions were performed with each hand, separated by a minimum of 30 s rest, and the mean value across all six trials was used for statistical analysis. Handgrip strength was additionally normalised to body mass (kg·kg^-1^) to provide a relative measure of strength.

For the Y-Balance Test, participants performed three successful trials in each of the anterior, posteromedial, and posterolateral reach directions using both the dominant and non-dominant limbs. Reach distances were normalised to limb length, measured from the anterior superior iliac spine to the distal aspect of the medial malleolus, and expressed as a composite score using equation 1:

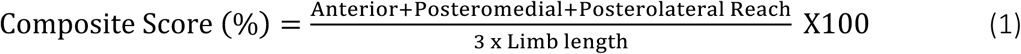

The mean composite score across the three trials for each limb was calculated, and the average of the dominant and non-dominant limb composite scores was used for subsequent statistical analysis.

### Saliva collection

Saliva samples were collected using the passive drool technique (Navazesh 1993) into sterile cryovials immediately before exercise, immediately following exercise, and 1 h post-exercise during both morning and evening trials. Saliva samples collected during the baseline circadian profiling day to characterise diurnal cortisol and melatonin profiles were obtained using the same collection procedures. Participants were instructed to refrain from eating, drinking (except water), chewing gum, or performing oral hygiene procedures for at least 1 h before each saliva collection. Following collection, samples were immediately snap frozen using dry ice and subsequently stored at −80 °C until biochemical analysis.

### Biochemical analyses

Frozen saliva samples were thawed on ice immediately prior to analysis and vortex mixed before aliquoting. Salivary biomarker concentrations were quantified using commercially available enzyme-linked immunosorbent assay (ELISA) kits according to the manufacturers’ instructions. Biomarkers quantified included melatonin (IBL International GmbH, Hamburg, Germany; RE54041), cortisol (Sigma-Aldrich, St. Louis, MO, USA; SE120038), brain-derived neurotrophic factor (BDNF; Sigma-Aldrich, RAB0026), interleukin-6 (IL-6; Merck Millipore, EZIL6-98K), sirtuin-1 (SIRT1; Sigma-Aldrich, RAB1699), and protein kinase B (AKT1; Upstate/Millipore, 17-455).

Preliminary assay optimisation demonstrated that acetone-mediated protein precipitation improved the detection of low abundance SIRT1 and AKT1 in saliva. Consequently, samples analysed for these biomarkers were concentrated by acetone precipitation prior to ELISA analysis. Briefly, five volumes of pre-chilled acetone were added to each saliva sample, mixed by inversion, and incubated at −20 °C for 2 h. Samples were subsequently centrifuged at 5,000 × g for 10 min, after which the supernatant was carefully decanted and discarded. The resulting protein pellet was resuspended in the assay diluent supplied with the respective ELISA kit. No further sample dilution was performed prior to analysis. BDNF and IL-6 samples were analysed without prior concentration, as pilot optimisation demonstrated sufficient endogenous concentrations for direct quantification.

All standards were prepared according to the manufacturers’ instructions and analysed in triplicate on each assay plate. Standard curves were generated using ordinary least-squares linear regression in Microsoft Excel (Microsoft Corp., Redmond, WA, USA), and analyte concentrations for unknown samples were interpolated from the resulting calibration curves. Only standard curves demonstrating acceptable linearity (R^2^≥ 0.99) were accepted for analysis. Blank absorbance values were subtracted from all standards and sample readings prior to concentration determination. All samples from an individual participant were analysed on the same assay plate to minimise inter-assay variability. Absorbance was measured at 450 nm using a microplate reader (BioTek Instruments Inc. Winooski, VT, USA), within the manufacturer’s recommended development time. To account for variability in saliva concentration between samples, total protein concentration was determined using a bicinchoninic acid (BCA) protein assay. Biomarker concentrations obtained during the exercise trials were subsequently normalised to total salivary protein concentration and expressed relative to total protein content prior to primary statistical analysis. Cortisol and melatonin concentrations obtained during baseline diurnal profiling were expressed per unit volume of saliva.

### Statistical analysis

Statistical analyses were performed using R (version 4.6.0). Continuous variables were assessed for distributional characteristics and model assumptions through visual inspection of histograms, quantile–quantile plots, and residual diagnostic plots. Descriptive data are presented as mean ± standard deviation (SD), unless otherwise stated. Between-group differences in participant characteristics and habitual sleep behaviour were assessed using independent samples comparisons.

Baseline diurnal cortisol and melatonin concentrations were analysed using separate linear mixed-effects models, with age group (young vs. older), clock time (08:00, 12:00, 16:00, and 20:00 h), and their interaction included as fixed effects, and participant identity included as a random intercept. Single component 24-h cosinor models were additionally used to descriptively characterise the temporal organisation of salivary endocrine concentrations, with mesor and amplitude estimated from the fitted sine and cosine coefficients. Given the restricted daytime sampling period, these models were not interpreted as direct measures of endogenous circadian phase.

Physiological variables recorded during the exercise trials were analysed using a two-factor mixed-design approach, with age group as the between-participant factor and exercise timing (morning vs. evening) as the within-participant factor. Functional performance outcomes were analysed using separate linear mixed-effects models, with age group, exercise timing, assessment time (pre- vs. post-exercise), and all corresponding two- and three-way interactions included as fixed effects. Similarly, salivary biomarker concentrations obtained during the exercise trials were analysed using separate linear mixed-effects models, with age group, exercise timing, sampling time (pre-exercise, immediately post-exercise and 1 h post-exercise), and all interaction terms included as fixed effects. Participant identity was included as a random intercept in each model to account for repeated observations. Linear mixed-effects models were fitted using restricted maximum likelihood estimation and sum-to-zero contrast coding. Main and interaction effects were assessed using Type III Wald χ^2^ tests. Post-hoc comparisons were performed using estimated marginal means, with Šidák adjustment for multiple comparisons.

To assess the influence of total salivary protein normalisation on the statistical outcomes, sensitivity analyses were performed using non-normalised biomarker concentrations expressed per unit volume. Identical factorial linear mixed-effects models were fitted to the protein-normalised and non-normalised datasets. Total salivary protein concentrations were additionally analysed using the same mixed-effects model structure. Protein-normalised biomarker concentrations were retained as the primary analytical outcome, with non-normalised analyses considered exploratory.

Exploratory associations between acute changes in salivary biomarker concentrations and functional performance were investigated using linear mixed-effects models. Change scores were calculated as immediate post-exercise minus pre-exercise values, with biomarker change scores standardised prior to model fitting. Separate models were fitted for each biomarker–functional outcome combination, including biomarker change, age group, and exercise timing as fixed effects and participant identity as a random intercept. Regression coefficients and corresponding 95 % confidence intervals were calculated, with p values adjusted across the 18 associations using the Benjamini–Hochberg false discovery rate procedure. Statistical significance was accepted at p < 0.05. Given the exploratory nature of the study, individual biomarker model effects were not additionally adjusted for multiplicity across biomarkers, and findings were interpreted in the context of the overall pattern of results.

## Results

### Participant characteristics and habitual sleep behaviour

Twenty-one participants completed the study, comprising 12 young adults and nine older adults (Table 1). As expected, the groups differed significantly in age (27.7 ± 2.6 vs. 68.1 ± 2.6 years, respectively; p < 0.001), but there were no significant between-group differences in height, body mass, Composite Morningness Questionnaire score, habitual caffeine intake or habitual sleep duration (all p ≥ 0.474). However, habitual sleep midpoint occurred significantly earlier in older compared with young adults (01:16 ± 00:53 vs. 03:01 ± 01:01 h, respectively; p < 0.001), representing a difference of approximately 1 h 45 min. Thus, despite comparable habitual sleep duration and self-reported chronotype scores, the two age groups demonstrated distinct habitual sleep timing.

### Baseline diurnal cortisol and melatonin profiles

Baseline salivary cortisol concentrations demonstrated pronounced variation across the sampling day (Figure 2A). Linear mixed-effects modelling identified significant main effects of age group (χ^2^(1) = 35.01, p < 0.001) and clock time (χ^2^(3) = 604.68, p < 0.001), together with a significant age group x clock time interaction (χ^2^(3) = 41.13, p < 0.001). In young adults, cortisol concentrations progressively declined from 9.15 ± 0.88 ng·mL^-1^ at 08:00 h to 1.35 ± 0.78 ng·mL^-1^ at 20:00 h. A similar, albeit less pronounced, temporal decline was observed in older adults, with concentrations decreasing from 6.82 ± 1.07 to 2.25 ± 1.34 ng·mL^-1^ over the corresponding period.

**Figure 2.**
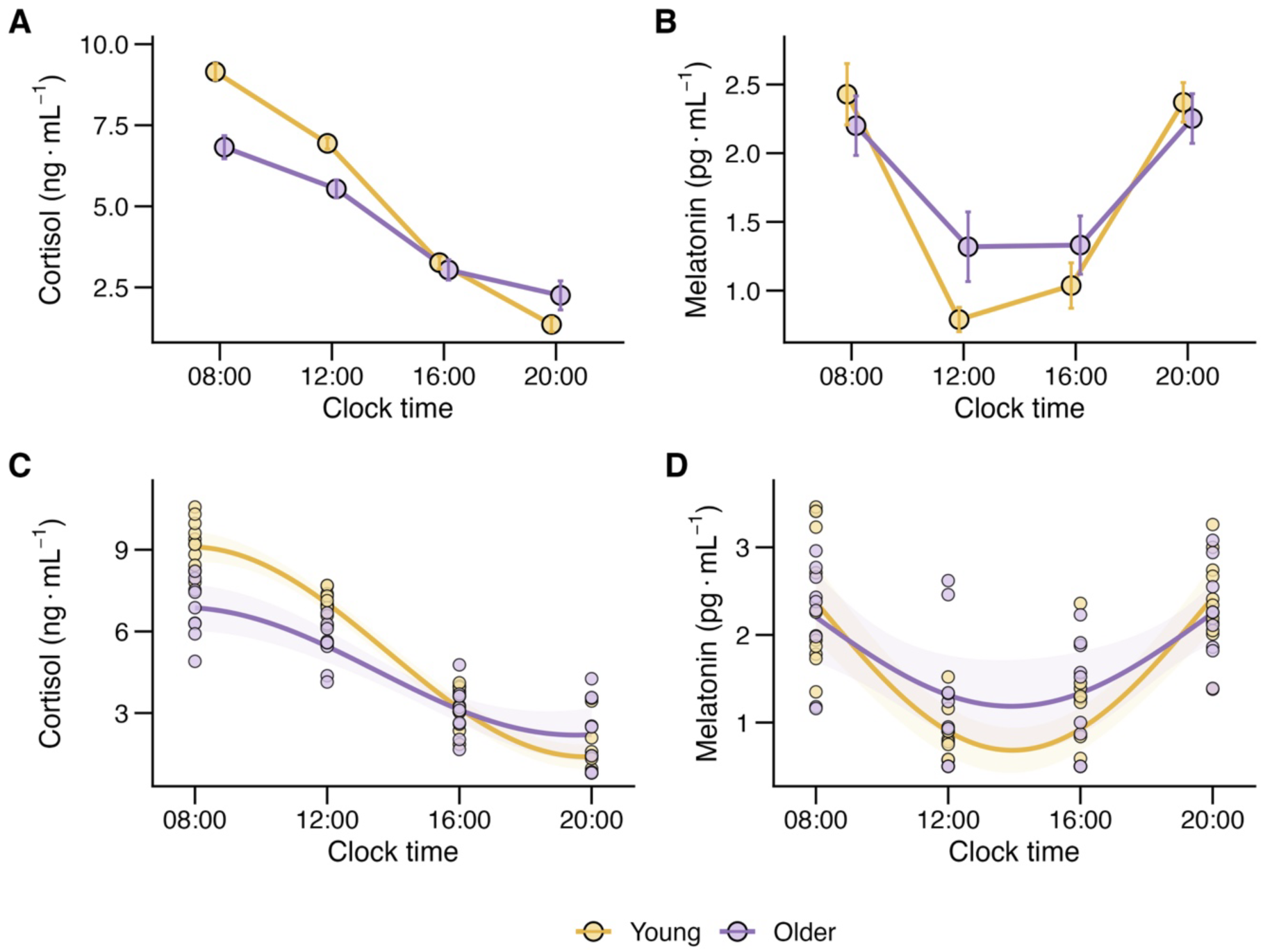
Diurnal profiles of salivary cortisol and melatonin concentrations in young and older adults. Mean salivary cortisol (A) and melatonin (B) concentrations measured at 08:00, 12:00, 16:00, and 20:00 h. Data are presented as mean ± SEM. Single component 24-h cosinor fits for cortisol (C) and melatonin (D) illustrate the temporal organisation of salivary hormone concentrations across the observed sampling period. Individual data points represent participant-level measurements, solid lines represent fitted cosinor profiles, and shaded regions indicate pointwise 95 % confidence intervals calculated using participant clustered robust standard errors. Young adults (n = 12) are represented in gold and older adults (n = 9) in purple.

Šidák-adjusted post-hoc comparisons demonstrated significantly higher cortisol concentrations in young compared with older adults at 08:00 h (mean difference 2.33 ng·mL-^1^, p < 0.001) and 12:00 h (mean difference 1.40 ng·mL^-1^, p = 0.017), with no significant between-group differences at 16:00 or 20:00 h. Within the young group, cortisol concentrations were significantly lower at each successive sampling time (all adjusted p < 0.001), whereas in older adults a significant decline was observed between 12:00 and 16:00 h (p < 0.001).

Salivary melatonin concentrations also varied significantly across clock time (χ^2^(3) = 122.70, p < 0.001), with a significant age group x clock time interaction (χ^2^(3) = 8.83, p = 0.032), but no overall main effect of age group (χ^2^(1) = 0.75, p = 0.388; Figure 2B). In young adults, concentrations decreased from 2.43 ± 0.77 pg·mL^-1^ at 08:00 h to 0.79 ± 0.31 pg·mL^-1^ at 12:00 h, before increasing to 2.37 ± 0.50 pg·mL^-1^ at 20:00 h. Older adults demonstrated a comparable temporal profile, although the magnitude of daytime variation was less pronounced. In both age groups, melatonin concentrations were significantly lower at 12:00 and 16:00 h compared with 08:00 and 20:00 h (all adjusted p < 0.01). No significant between-group differences were observed at individual sampling times.

Single component 24-h cosinor models further characterised the observed diurnal endocrine profiles (Figure 2C,D). Significant sinusoidal fits were observed for cortisol in both young and older adults (both p < 0.001), with estimated mesors of 5.25 and 4.54 ng·mL^-1^ and amplitudes of 3.86 and 2.35 ng·mL^-1^, respectively. Significant fits were similarly observed for melatonin in young (p < 0.001) and older adults (p = 0.009), with estimated mesors of 2.40 and 2.23 pg·mL^-1^ and amplitudes of 1.72 and 1.04 pg·mL^-1^, respectively. Descriptively, both endocrine markers exhibited lower fitted amplitudes in older adults. Given the restricted daytime sampling window, these models were used to characterise the observed temporal profiles rather than establish endogenous circadian phase.

### Physiological characteristics of morning and evening exercise

Physiological characteristics of the morning and evening exercise trials are presented in Table 2. As expected, mean and peak exercise heart rates were significantly higher in young compared with older adults (both p < 0.001), reflecting the age-dependent prescription of exercise intensity. Neither mean nor peak heart rate differed significantly according to exercise timing (p = 0.595 and p = 0.193, respectively). Both age groups exercised close to the prescribed intensity of 70 % of age-predicted maximal heart rate. Although achieved relative exercise intensity was modestly higher in young compared with older adults (p = 0.011), there was no significant main effect of exercise timing (p = 0.564) or age group x exercise timing interaction (p = 0.664).

**Table 2.** Physiological characteristics of morning and evening exercise trials in young and older adults.

| **Variable** | **Young (n = 12)** |  | **Older (n = 9)** |  |
|  | **AM** | **PM** | **AM** | **PM** |
|---|---|---|---|---|
| Target HR (bpm) | 134.6 ± 1.8 | 134.6 ± 1.8 | 106.3 ± 1.8 | 106.3 ± 1.8 |
| Mean HR (bpm) | 135.8 ± 3.4 | 136.0 ± 4.0 | 104.4 ± 5.5 | 105.4 ± 2.6 |
| Exercise intensity (% HRmax) | 70.6 ± 1.3 | 70.7 ± 1.8 | 68.7 ± 2.7 | 69.4 ± 2.4 |
| Peak HR (bpm) | 144.1 ± 2.0 | 143.6 ± 2.3 | 116.8 ± 2.2 | 116.1 ± 2.6 |
| Distance (km) | 13.61 ± 1.78 | 13.06 ± 1.43 | 10.99 ± 1.12 | 12.12 ± 0.82 |
| **Statistical comparisons (p values)** |  |  |  |  |
| **Variable** | **Age group** | **Exercise timing** | **Age × timing (p)** |  |
| Target HR | — | — | — |  |
| Mean HR | <0.001 | 0.595 | 0.717 |  |
| Exercise intensity (% HRmax) | 0.011 | 0.564 | 0.664 |  |
| Peak HR | <0.001 | 0.193 | 0.808 |  |
| Distance | 0.001 | 0.486 | 0.050 |  |

Data are presented as mean ± standard deviation (SD). AM, morning exercise (08:00 h); PM, evening exercise (18:00 h); HR, heart rate; HRmax, age-predicted maximal heart rate (220 − age). Relative exercise intensity was calculated as mean exercise heart rate expressed as a percentage of age-predicted HRmax. Statistical comparisons were performed using a two-factor mixed design analysis, with age group as the between participant factor and exercise timing as the within-participant factor. Target heart rate was prescribed according to age and was not subjected to inferential statistical analysis.

Total distance travelled was significantly greater in young compared with older adults (p = 0.001), with no overall main effect of exercise timing (p = 0.486). An age group x exercise timing interaction was observed (p = 0.0496), characterised by a numerically greater distance travelled during evening exercise in older adults and a modest reduction in young adults. However, within-group comparisons did not remain significant following adjustment for multiple comparisons.

### Functional responses to morning and evening exercise

Functional performance differed according to exercise timing, with additional age-dependent changes following acute exercise (Figure 3). For 30-s sit-to-stand performance, significant main effects of exercise timing (χ^2^(1) = 44.86, p < 0.001) and assessment time (χ^2^(1) = 44.86, p < 0.001) were observed, together with a significant age group x assessment time interaction (χ^2^(1) = 20.48, p < 0.001). No main effect of age group or other interaction effects were significant (all p ≥ 0.277).

**Figure 3.**
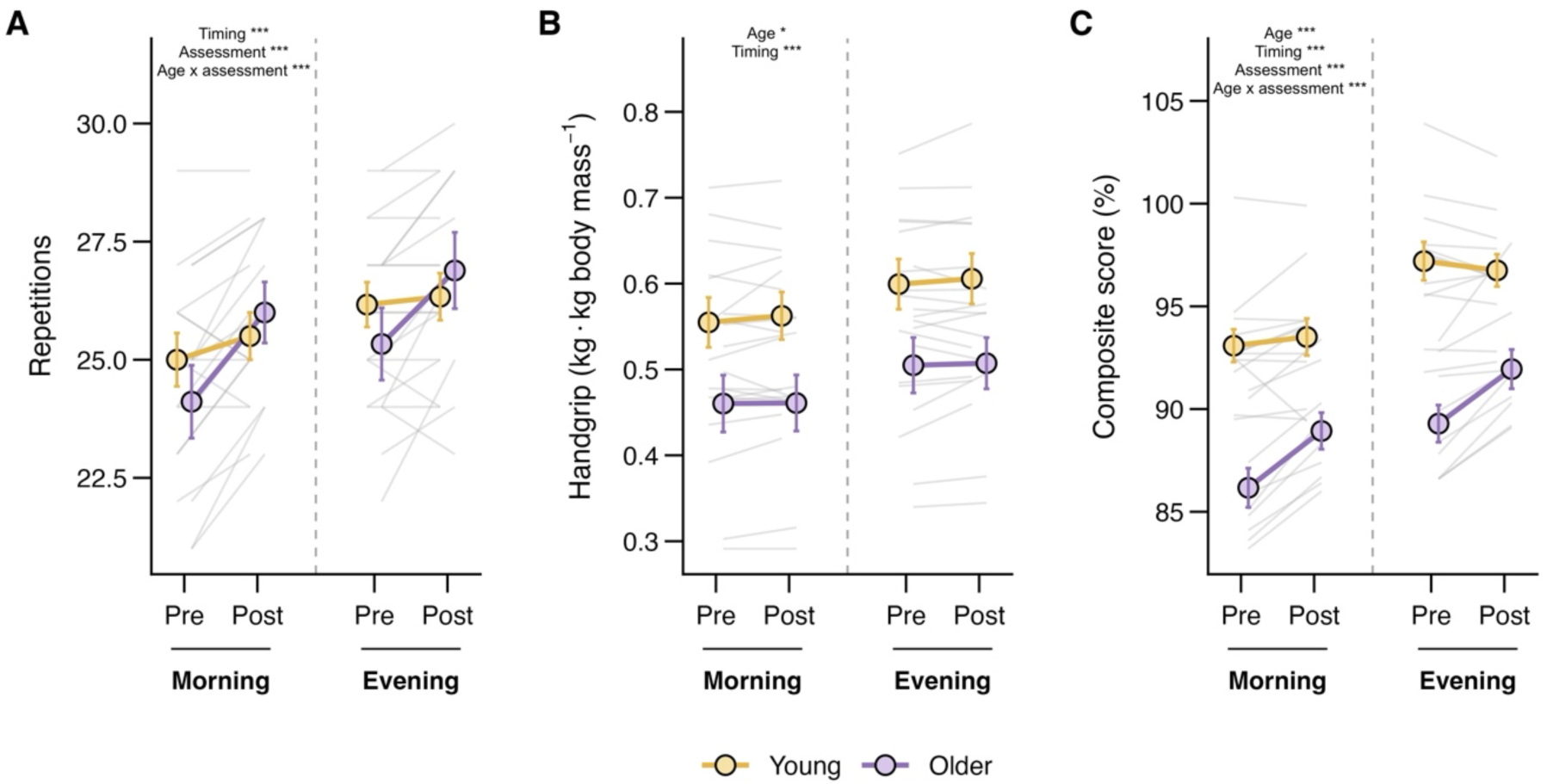
Functional performance responses to acute morning and evening exercise in young and older adults. Sit-to-stand performance (A), body mass-normalised handgrip strength (B), and Y-Balance composite score (C) were assessed immediately before (Pre) and following (Post) acute moderate intensity cycling exercise performed in the morning and evening. Coloured points and connecting lines represent group means ± SEM, whilst grey lines represent individual participant responses within each exercise condition. Young adults (n = 12) are represented in gold and older adults (n = 9) in purple. Statistical annotations indicate significant main and interaction effects from the overall factorial linear mixed-effects models. *p < 0.05; **p < 0.01; ***p < 0.001.

Pre-exercise sit-to-stand performance was significantly higher during evening compared with morning testing in both young (26.2 ± 1.6 vs. 25.0 ± 2.0 repetitions, respectively; adjusted p = 0.004) and older adults (25.3 ± 2.3 vs. 24.1 ± 2.3 repetitions, respectively; adjusted p = 0.013). The age group x assessment time interaction reflected greater pre-to-post exercise improvements in older adults, with performance increasing from 24.1 ± 2.3 to 26.0 ± 1.9 repetitions following morning exercise and from 25.3 ± 2.3 to 26.9 ± 2.4 repetitions following evening exercise (both adjusted p < 0.001). No significant pre-to-post exercise changes were observed in young adults (Figure 3A).

Relative handgrip strength demonstrated significant main effects of age group (χ^2^(1) = 5.14, p = 0.023) and exercise timing (χ^2^(1) = 162.16, p < 0.001), with no main effect of assessment time (p = 0.225) or significant interaction effects (all p ≥ 0.435). In young adults, pre-exercise relative handgrip strength was approximately 8 % higher during evening compared with morning testing (0.599 ± 0.101 vs. 0.555 ± 0.101 kg·kg^-1^, respectively; adjusted p < 0.001). A comparable temporal difference was observed in older adults, with pre-exercise strength approximately 9.7 % higher during evening testing (0.505 ± 0.097 vs. 0.460 ± 0.099 kg·kg^-1^, respectively; adjusted p < 0.001). Higher evening values were maintained following exercise in both age groups (both adjusted p < 0.001), with no significant pre-to-post exercise changes (Figure 3B).

Y-Balance performance demonstrated significant main effects of age group (χ^2^(1) = 24.10, p < 0.001), exercise timing (χ^2^(1) = 331.59, p < 0.001) and assessment time (χ^2^(1) = 53.07, p < 0.001), together with a significant age group x assessment time interaction (χ^2^(1) = 54.05, p < 0.001). No other interaction effects were significant (all p ≥ 0.098). Young adults demonstrated higher Y-Balance scores than older adults before both morning (93.1 ± 2.8 vs. 86.2 ± 2.9 %; adjusted p < 0.001) and evening exercise (97.2 ± 3.2 vs. 89.3 ± 2.7 %; adjusted p < 0.001). Performance was also significantly higher during evening compared with morning testing in both age groups (all adjusted p < 0.001).

The age group x assessment time interaction reflected significant improvements in Y-Balance performance in older adults following both morning (86.2 ± 2.9 to 88.9 ± 2.7 %) and evening exercise (89.3 ± 2.7 to 91.9 ± 2.9 %; both adjusted p < 0.001), whereas no significant pre-to-post exercise changes were observed in young adults (Figure 3C). Collectively demonstrating a consistent evening advantage in functional performance across age groups, alongside age-dependent pre-to-post exercise changes in sit-to-stand and dynamic balance performance. There was no significant evidence that the magnitude of these acute functional changes differed according to exercise timing.

### Acute cortisol and melatonin responses to morning and evening exercise

Salivary cortisol concentrations were strongly influenced by exercise timing (χ^2^(1) = 244.70, p < 0.001) and sampling time (χ^2^(2) = 16.44, p < 0.001), with no main effect of age group (χ^2^(1) = 0.87, p = 0.352) or significant interaction effects (all p ≥ 0.461; Figure 4A,B). Cortisol concentrations were consistently higher during morning compared with evening trials across the sampling period (all adjusted p < 0.001).

**Figure 4.**
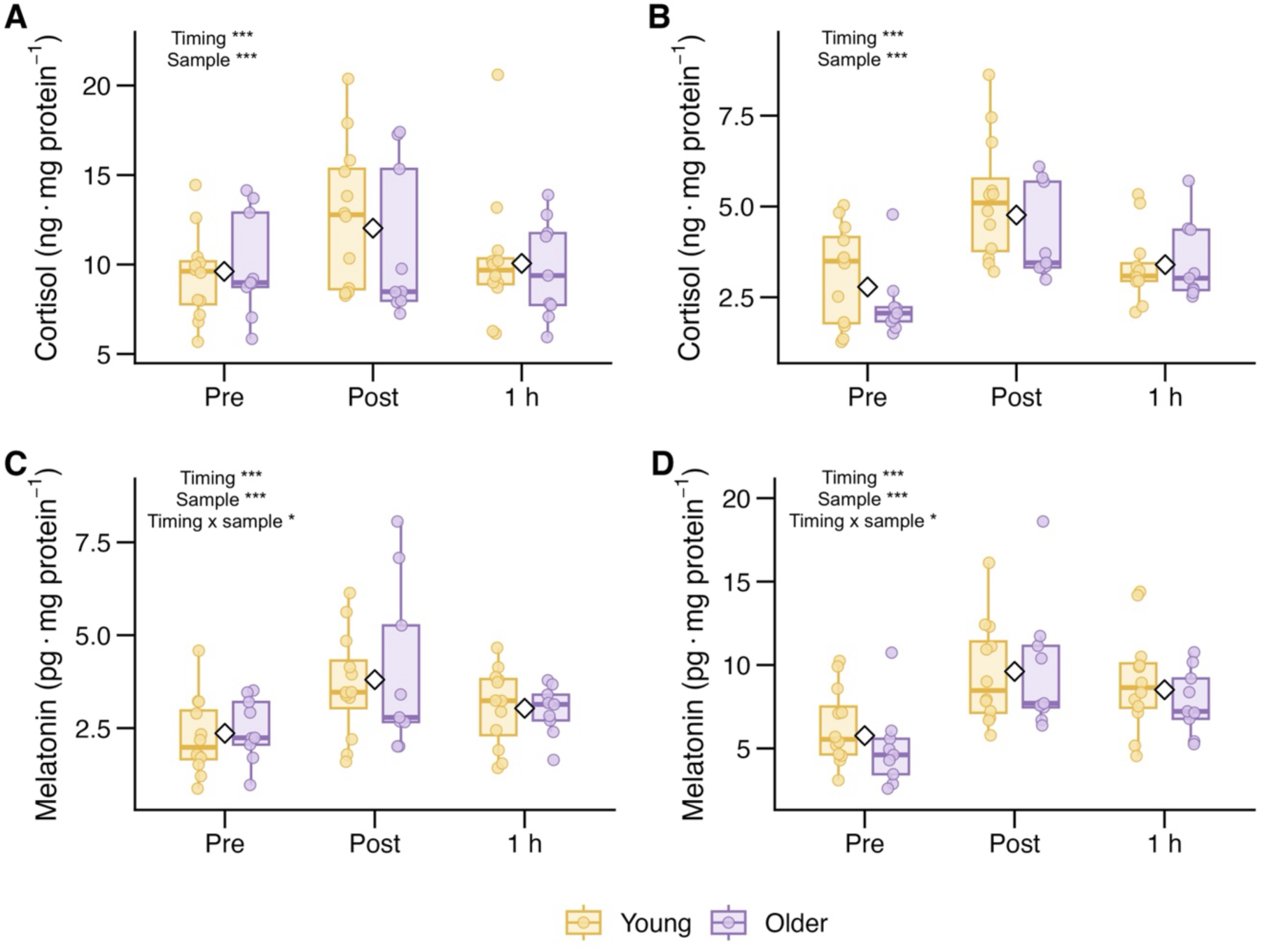
Acute salivary cortisol and melatonin responses to morning and evening exercise in young and older adults. Saliva samples were collected before (Pre), immediately after (Post), and 1 h following a 30-min bout of moderate intensity cycling performed in the morning (08:00 h) or evening (18:00 h). (A,B) Salivary cortisol concentrations during morning and evening exercise trials, respectively. (C,D) Salivary melatonin concentrations during morning and evening exercise trials, respectively. Biomarker concentrations were normalised to total salivary protein content. Individual observations are presented for young (n = 12) and older (n = 9) adults. Separate linear mixed-effects models were fitted for each biomarker, with age group, exercise timing, sampling time, and all interaction terms included as fixed effects, and participant identity included as a random intercept. Significant model effects are indicated within each panel: Timing, main effect of exercise timing; Sample, main effect of sampling time; Timing x sample, exercise timing x sampling time interaction. Statistical significance is denoted by *p < 0.05, **p < 0.01 and ***p < 0.001. Post-hoc comparisons were performed using estimated marginal means with Šidák adjustment for multiple comparisons.

During morning trials, cortisol concentrations in young adults increased numerically from 9.37 ± 2.47 ng·mg protein^-1^ before exercise to 12.73 ± 4.06 ng·mg protein^-1^ immediately post-exercise, before declining to 10.28 ± 3.75 ng·mg protein^-1^ at 1 h post-exercise. A comparable temporal profile was observed in older adults, with corresponding concentrations of 9.94 ± 2.95, 11.09 ± 4.27 and 9.77 ± 2.81 ng·mg protein^-1^, respectively. Similar temporal patterns were observed during evening trials, albeit at substantially lower concentrations. Despite the significant main effect of sampling time, individual within-group pre-to-post comparisons did not reach statistical significance following Šidák adjustment.

Salivary melatonin concentrations demonstrated significant main effects of exercise timing (χ^2^(1) = 151.17, p < 0.001) and sampling time (χ^2^(2) = 32.25, p < 0.001), together with a significant exercise timing x sampling time interaction (χ^2^(2) = 7.82, p = 0.020; Figure 4C,D). There was no main effect of age group (χ^2^(1) = 0.55, p = 0.459), and no interaction involving age group was significant (all p ≥ 0.245). Melatonin concentrations were consistently higher during evening compared with morning trials. During evening exercise, concentrations increased significantly from 6.33 ± 2.29 to 9.52 ± 3.08 pg·mg protein^-1^ in young adults (adjusted p = 0.035) and from 5.02 ± 2.44 to 9.75 ± 3.87 pg·mg protein^-1^ in older adults (adjusted p < 0.001), representing increases of approximately 50 % and 94 %, respectively. Concentrations remained numerically elevated at 1 h post-exercise in both age groups, although differences relative to pre-exercise values were no longer statistically significant (adjusted p = 0.179 and p = 0.408, respectively). No significant pre-to-post changes were observed during morning trials. Collectively, these findings demonstrate pronounced time-of-day differences in salivary cortisol and melatonin concentrations, with additional timing-dependent variation in the temporal melatonin response surrounding acute exercise, independent of any detectable age-related interaction.

### Acute BDNF and IL-6 responses to exercise

Salivary BDNF concentrations demonstrated a significant main effect of sampling time (χ^2^(2) = 8.15, p = 0.017), but no main effect of age group (χ^2^(1) = 1.77, p = 0.183) or exercise timing (χ^2^(1) = 0.54, p = 0.462; Figure 5A,B). No significant two- or three-way interactions were observed (all p ≥ 0.417). BDNF concentrations increased numerically immediately following exercise across both age groups and exercise conditions. In young adults, concentrations increased from 8521 ± 1918 to 11,232 ± 5184 pg·mg protein^-1^ during morning exercise and from 8843 ± 2556 to 10,692 ± 4530 pg·mg protein^-1^ during evening exercise, representing increases of approximately 32 % and 21 %, respectively. Corresponding increases of approximately 12 % and 27 % were observed in older adults during morning and evening exercise, respectively. Concentrations subsequently declined from immediate post-exercise values at 1 h post-exercise across all conditions. Despite the significant overall effect of sampling time, individual pairwise comparisons did not reach statistical significance following Šidák adjustment.

**Figure 5.**
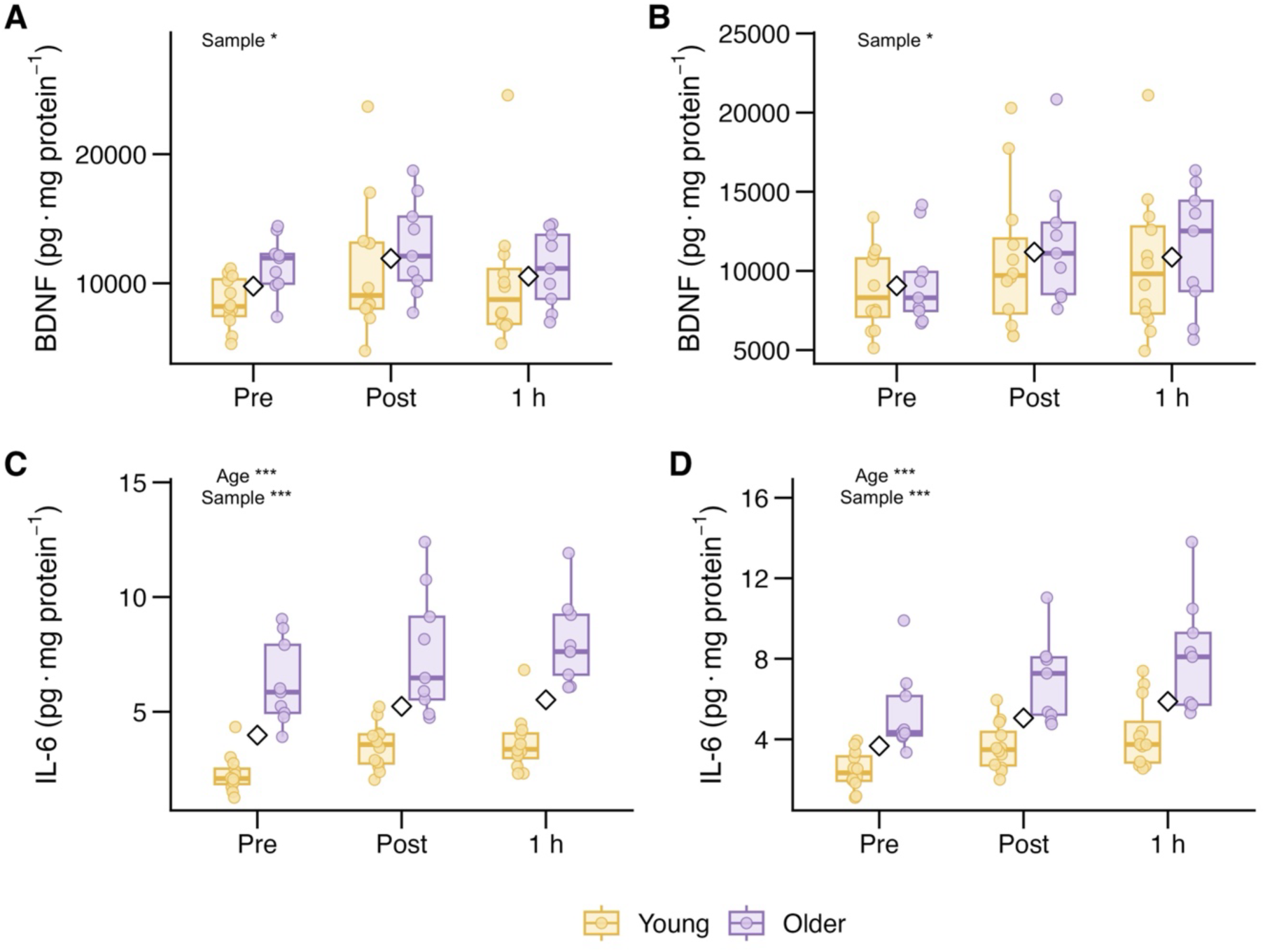
Acute salivary BDNF and IL-6 responses to morning and evening exercise in young and older adults. Saliva samples were collected before (Pre), immediately after (Post), and 1 h following a 30-min bout of moderate intensity cycling performed in the morning (08:00 h) or evening (18:00 h). (A,B) Salivary brain-derived neurotrophic factor (BDNF) concentrations during morning and evening exercise trials, respectively. (C,D) Salivary interleukin-6 (IL-6) concentrations during morning and evening exercise trials, respectively. Biomarker concentrations were normalised to total salivary protein content. Boxplots represent the median and interquartile range, with whiskers extending to the most extreme observations within 1.5 times the interquartile range. Individual data points represent observations from young (n = 12) and older (n = 9) adults, with white diamonds indicating group means. Separate linear mixed-effects models were fitted for each biomarker, with age group, exercise timing, sampling time and all interaction terms included as fixed effects, and participant identity included as a random intercept. Significant model effects are indicated within each panel: Age, main effect of age group; Sample, main effect of sampling time. Statistical significance is denoted by *p < 0.05 and ***p < 0.001. Post-hoc comparisons were performed using estimated marginal means with Šidák adjustment for multiple comparisons.

In contrast, salivary IL-6 concentrations demonstrated pronounced age-related differences (Figure 5C,D). Significant main effects of age group (χ^2^(1) = 74.05, p < 0.001) and sampling time (χ^2^(2) = 33.70, p < 0.001) were observed, whereas there was no main effect of exercise timing (χ^2^(1) = 0.14, p = 0.713). No significant interaction effects were identified (all p ≥ 0.133). Older adults exhibited significantly higher IL-6 concentrations than young adults before both morning (6.26 ± 1.83 vs. 2.27 ± 0.82 pg·mg protein^-1^, respectively; adjusted p < 0.001) and evening exercise (5.29 ± 2.03 vs. 2.45 ± 0.93 pg·mg protein^-1^, respectively; adjusted p = 0.020). These age-related differences persisted immediately following exercise and at 1 h post-exercise during both morning and evening trials (all adjusted p ≤ 0.002). IL-6 concentrations increased progressively across the sampling period in both age groups and exercise conditions, with a significant increase from pre-exercise to 1 h post-exercise observed in older adults during the evening trial (5.29 ± 2.03 to 8.06 ± 2.83 pg·mg protein^-1^; adjusted p = 0.016). BDNF and IL-6 exhibited significant temporal variation surrounding acute exercise, with IL-6 additionally demonstrating consistently higher concentrations in older adults. Neither biomarker exhibited significant evidence of timing- or age-dependent differences in the magnitude of the acute response.

### Age-dependent SIRT1 and AKT1 responses to acute exercise

Salivary SIRT1 concentrations demonstrated significant main effects of age group (χ^2^(1) = 56.26, p < 0.001) and sampling time (χ^2^(2) = 24.24, p < 0.001), together with a significant age group x sampling time interaction (χ^2^(2) = 9.78, p = 0.008; Figure 6A,B). There was no main effect of exercise timing (χ^2^(1) = 0.05, p = 0.828), and no other interaction effects were significant (all p ≥ 0.439). In young adults, SIRT1 concentrations increased significantly from 3.03 ± 0.60 to 5.16 ± 1.68 ng·mg protein-^1^ immediately following morning exercise (adjusted p < 0.001) and from 3.53 ± 1.49 to 5.22 ± 1.80 ng·mg protein^-1^ following evening exercise (adjusted p = 0.016), representing increases of approximately 70 % and 48 %, respectively. In contrast, no significant pre-to-post exercise changes were observed in older adults during either exercise condition. Although no significant between-group differences were observed before exercise, SIRT1 concentrations were significantly higher in young compared with older adults immediately following both morning (5.16 ± 1.68 vs. 2.46 ± 0.61 ng·mg protein^-1^) and evening exercise (5.22 ± 1.80 vs. 2.23 ± 0.90 ng·mg protein^-1^; both adjusted p < 0.001). These between-group differences persisted at 1 h post-exercise during both morning (adjusted p = 0.009) and evening trials (adjusted p = 0.039).

**Figure 6.**
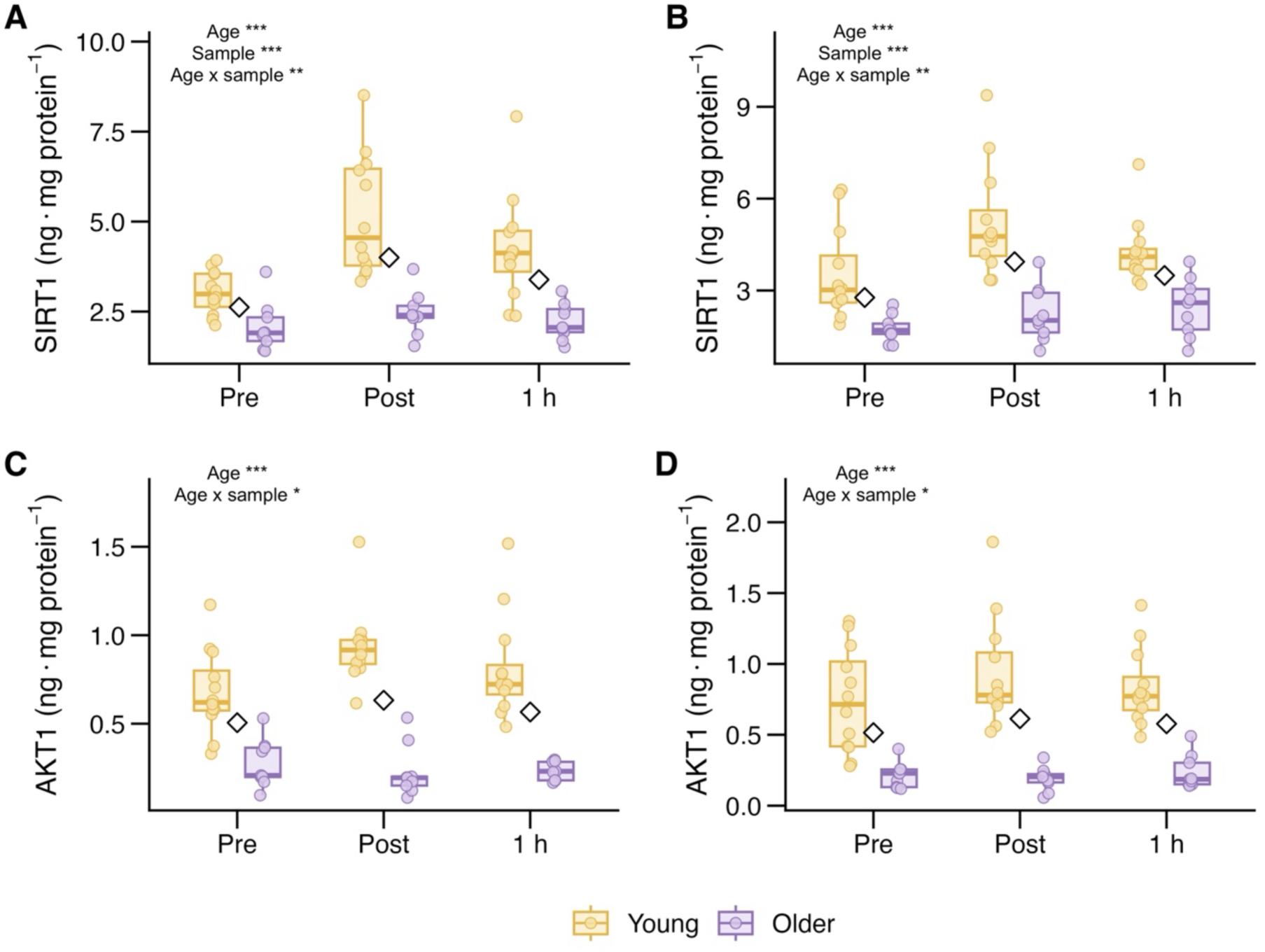
Age-dependent salivary SIRT1 and AKT1 responses to morning and evening exercise. Saliva samples were collected before (Pre), immediately after (Post), and 1 h following a 30-min bout of moderate intensity cycling performed in the morning (08:00 h) or evening (18:00 h). (A,B) Salivary sirtuin 1 (SIRT1) concentrations during morning and evening exercise trials, respectively. (C,D) Salivary protein kinase B alpha (AKT1) concentrations during morning and evening exercise trials, respectively. Biomarker concentrations were normalised to total salivary protein content. Boxplots represent the median and interquartile range, with whiskers extending to the most extreme observations within 1.5 times the interquartile range. Individual data points represent observations from young (n = 12) and older (n = 9) adults, with white diamonds indicating group means. Separate linear mixed-effects models were fitted for each biomarker, with age group, exercise timing, sampling time and all interaction terms included as fixed effects, and participant identity included as a random intercept. Significant model effects are indicated within each panel: Age, main effect of age group; Sample, main effect of sampling time; Age x sample, age group x sampling time interaction. Statistical significance is denoted by *p < 0.05, **p < 0.01 and ***p < 0.001. Post-hoc comparisons were performed using estimated marginal means with Šidák adjustment for multiple comparisons.

Salivary AKT1 concentrations similarly demonstrated a significant main effect of age group (χ^2^(1) = 89.63, p < 0.001) and a significant age group x sampling time interaction (χ^2^(2) = 7.66, p = 0.022; Figure 6C,D). However, neither exercise timing (χ^2^(1) = 0.01, p = 0.919) nor sampling time (χ^2^(2) = 4.07, p = 0.130) demonstrated a significant main effect, and no other interaction effects were significant (all p ≥ 0.430). AKT1 concentrations were consistently higher in young compared with older adults across all corresponding sampling times during morning and evening trials (all adjusted p ≤ 0.0173). In young adults, concentrations increased numerically from 0.678 ± 0.237 to 0.935 ± 0.216 ng·mg protein^-1^ following morning exercise and from 0.741 ± 0.369 to 0.931 ± 0.384 ng·mg protein^-1^ following evening exercise. In contrast, older adults demonstrated numerical reductions in AKT1 concentrations immediately following both morning and evening exercise. Despite the significant age group x sampling time interaction, individual within-group comparisons did not reach statistical significance following Šidák adjustment. Together SIRT1 and AKT1 demonstrated age-dependent temporal responses surrounding acute exercise, with no significant evidence that these responses were modified by exercise timing.

### Sensitivity analysis of salivary biomarker normalisation

Total salivary protein concentrations were significantly lower in older compared with young adults (χ^2^(1) = 11.30, p < 0.001), with no significant main effects of exercise timing or sampling time, or significant interaction effects (all p ≥ 0.369). Given this age-related difference, sensitivity analyses were performed using non-normalised salivary biomarker concentrations to determine whether the principal findings were dependent on normalisation to total salivary protein (Supplementary Table S1).

All significant main and interaction effects identified in the protein normalised analyses remained statistically significant when analysing non-normalised biomarker concentrations. Specifically, the exercise timing x sampling time interaction for melatonin and the age group x sampling time interactions for SIRT1 and AKT1 were retained (all p < 0.001). Additional significant effects were identified in the non-normalised analyses, including main effects of age group for cortisol and melatonin (both p < 0.001), age group x exercise timing interactions for cortisol (p < 0.001) and melatonin (p = 0.002), age group x sampling time interactions for cortisol (p = 0.002) and IL-6 (p < 0.001), and a main effect of sampling time for AKT1 (p < 0.001). These sensitivity analyses demonstrate that the principal biomarker findings were robust to the removal of total salivary protein normalisation, although the identification of additional significant effects indicates that the normalisation approach influenced the statistical outcomes.

### Associations between exercise-induced biomarker and functional responses

Exploratory associations between immediate pre-to-post exercise changes in salivary biomarker concentrations and functional performance were investigated using linear mixed-effects models accounting for age group, exercise timing, and repeated observations within participants (Supplementary Table S2). Nominally significant negative associations were observed between changes in Y-balance performance and changes in cortisol (β = −0.493, p = 0.006), IL-6 (β = −0.380, p = 0.034), and SIRT1 (β = −0.498, p = 0.026). A positive association was also observed between changes in cortisol and sit-to-stand performance (β = 0.320, p = 0.036). However, none of these associations remained statistically significant following false discovery rate correction across the 18 biomarker functional outcome comparisons (all adjusted p ≥ 0.113). Additional sensitivity analyses accounting for participant-level clustering and distinguishing within-participant from between-participant variation similarly identified no statistically significant associations following correction for multiple comparisons.

## Discussion

The principal finding of the present study was that time-of-day and ageing differentially influenced functional performance and salivary biomarker profiles before and after acute exercise. Consistent with our hypothesis, functional performance was superior during evening testing in both age groups, whilst acute functional improvements were more dependent upon age than exercise timing. Similarly, pronounced morning–evening differences in endocrine biomarkers contrasted with predominantly age-dependent differences in inflammatory and metabolic biomarkers. Of particular novelty were the age-dependent temporal responses of salivary SIRT1 and AKT1, with significant post-exercise increases in SIRT1 observed only in young adults, in partial support for our hypothesis that ageing modifies biochemical responsiveness to exercise. By integrating habitual sleep behaviour and diurnal endocrine profiles with functional and biochemical assessments, these findings suggest that the temporal regulation of physical performance does not necessarily coincide with that of physiological responsiveness to exercise.

The evening advantage in functional performance is consistent with recent investigations of handgrip strength and aerobic exercise performance (Grgic 2026; Singh et al. 2026; Hesketh et al. 2026), extending these observations to older adults despite differences in habitual sleep timing and diurnal endocrine profiles. However, evidence supporting a preferential time-of-day for metabolic responses to exercise remains inconsistent. Kim et al. (2015) reported greater circulating IL-6 responses following evening endurance exercise in young adults, contrasting with the absence of timing-dependent salivary IL-6 responses herein, potentially reflecting differences in exercise duration, intensity, and sampling medium. A recent systematic review identified limited evidence supporting a consistent time-of-day advantage for metabolic responses to exercise (Dighriri et al. 2024), whilst a subsequent randomised controlled trial reported comparable improvements in insulin sensitivity, muscle strength, and thickness following morning and evening resistance training (Dighriri et al. 2026). Despite the distinction between acute responses and longer term adaptations, these observations suggest that superior physical performance does not necessarily confer enhanced metabolic responsiveness, with the present study extending this concept to ageing. Interestingly, older adults demonstrated greater improvements in sit-to-stand and dynamic balance performance following exercise, irrespective of exercise timing (Figure 3). These observations may reflect a greater capacity for acute functional improvement in older individuals, potentially mediated by exercise associated changes in neuromuscular function, although repeated assessment effects cannot be excluded.

Older adults exhibited less pronounced daytime variation in salivary cortisol and melatonin concentrations (Figure 2). Cortisol concentrations declined by approximately 85 % between 08:00 and 20:00 h in young adults, compared with 67 % in older adults, consistent with previously reported attenuated diurnal profiles (Heaney et al. 2012; Miller et al. 2016). Specifically, Heaney et al. (2012) characterised salivary cortisol at six time points in 24 young and 48 older adults, identifying lower morning concentrations and a less pronounced diurnal decline with ageing. Similarly, Zhou et al. (2003) reported reduced nocturnal peak and elevated daytime melatonin concentrations in older adults following serial 24-h sampling. Although between-group differences at individual sampling times were not significant in the current study, numerically higher midday melatonin concentrations in older adults are consistent with these observations. However, the analytical challenges associated with quantifying low daytime melatonin concentrations necessitate cautious interpretation (Kennaway 2024). The earlier habitual sleep midpoint in older adults (approximately 105 min), despite comparable chronotype scores, may partially explain endocrine differences at equivalent clock times, particularly given the influence of time since awakening on cortisol secretion. Although restricted daytime sampling precludes definitive conclusions regarding endogenous circadian phase or amplitude, these observations provide important physiological context for interpreting endocrine responses surrounding exercise.

The influence of exercise timing on endocrine responses appeared hormone specific, with timing dependent temporal responses evident only for melatonin (Figure 4). The absence of significant individual pre-to-post exercise changes in cortisol may reflect the moderate exercise intensity. For example, VanBruggen et al. (2011) reported significant increases in salivary cortisol following 30 min of cycling at 80 % VO2max, but not at 40 % or 60 % VO2max. Conversely, melatonin concentrations increased significantly following evening, but not morning exercise in both age groups. This contrasts with Marrin et al. (2011), who reported greater increases following 30 min of cycling at 70 % VO2peak at 08:00 compared with 17:00 h in young men. Differences in relative exercise intensity, pre-exercise concentrations, and exercise timing relative to endogenous melatonin onset may explain these contrasting observations. Although Marrin et al. (2011) expressed melatonin concentrations per unit volume rather than relative to total salivary protein content, the exercise timing x sampling time interaction was retained when analysing non-normalised concentrations (Supplementary Table S1), suggesting that differences in normalisation alone are unlikely to explain these contrasting findings.

Despite evidence that exercise modifies human circadian physiology in a time-dependent manner (Kim et al. 2023), whether ageing modifies circadian responsiveness to exercise remains poorly understood. Indeed, Albalak et al. (2026) identified no significant differences in dim-light melatonin onset following two weeks of morning compared with evening physical activity in older adults. Although the present study examined acute changes in melatonin concentrations rather than circadian phase resetting, our findings suggest that time-of-day-dependent variation in melatonin responses surrounding exercise is evident in both young and older adults. However, the contribution of the endogenous evening rise in melatonin secretion cannot be excluded.

Neither salivary BDNF nor IL-6 exhibited significant timing dependent responses, although both demonstrated significant variation across the exercise sampling period (Figure 5). The overall increase in salivary BDNF concentrations is consistent with previously reported increases in serum BDNF following acute aerobic exercise in older adults (Máderová et al. 2019). Conversely, Babaei et al. (2016) reported reductions in salivary BDNF following exhaustive exercise in young adults, suggesting that both exercise intensity and biological sampling medium may influence the observed response. Unlike BDNF, salivary IL-6 concentrations were consistently higher in older adults, irrespective of exercise timing or sampling time, potentially reflecting the increased inflammatory burden associated with ageing (Ferrucci and Fabbri 2018). Whilst salivary IL-6 concentrations do not necessarily reflect circulating concentrations (Cullen et al. 2015), these observations identify age-associated differences in the salivary biochemical environment that were further evident in proteins associated with cellular metabolic regulation.

Salivary SIRT1 concentrations exhibited age dependent responses surrounding acute exercise, with significant post exercise increases in young but not older adults (Figure 6A,B). SIRT1 is an NAD^+^-dependent deacetylase that regulates mitochondrial biogenesis, metabolic homeostasis, cellular stress responses, and circadian clock function, and has been implicated in the health promoting effects of exercise during ageing (Covarrubias et al. 2021; de Araújo Leite et al. 2026). However, evidence supporting the acute regulation of SIRT1 by exercise in humans remains inconsistent. A systematic review of 34 studies identified increases in skeletal muscle SIRT1 gene expression predominantly following high-intensity exercise or exercise performed in a fasted state, whereas increases in circulating SIRT1 concentrations were more consistently associated with exercise training (Juan et al. 2023). The increased salivary SIRT1 concentrations following moderate intensity exercise in young, but not older, adults may reflect altered cellular stress responses during ageing, potentially associated with reduced NAD^+^ availability and increased oxidative and inflammatory stress (Covarrubias et al. 2021). However, SIRT1 abundance is not necessarily indicative of enzymatic activity; Gurd et al. (2010) demonstrated increased skeletal muscle SIRT1 activity following exercise training despite reduced protein abundance. Interestingly, despite the reciprocal regulatory relationship between SIRT1 and the molecular circadian clock (Nakahata et al. 2008), salivary SIRT1 responses were influenced by age but not detectably by exercise timing. Whilst the physiological origin and functional significance of salivary SIRT1 remain to be established, these data highlight its potential as a non-invasive biomarker of age-dependent biochemical responsiveness to exercise.

Our data demonstrate that AKT1 concentrations were consistently lower in older adults, alongside a significant age x sampling time interaction (Figure 6C,D). AKT1 is central to PI3K–AKT signalling, regulating cellular growth and protein metabolism through downstream effectors including mTORC1. Impaired activation of this pathway has previously been implicated in age-associated anabolic resistance. Fry et al. (2011) reported increased skeletal muscle AKT phosphorylation following resistance exercise in young, but not older, adults, coinciding with attenuated muscle protein synthesis in older participants. Notably, total AKT abundance remained unchanged throughout the 24-h recovery period, highlighting the distinction between protein abundance and post-translational regulation. Furthermore, a recent systematic review of 46 studies identified reduced basal and postprandial muscle protein synthesis in older adults, whereas most studies reported no significant age-associated differences following exercise (Kristiansen et al. 2026), suggesting anabolic responsiveness may be preserved during ageing. Although the age dependent temporal profiles observed in our study are consistent with altered biochemical responsiveness, but the absence of significant pre-to-post exercise changes limits interpretation of its acute regulation by exercise. Our data show consistently lower concentrations in older adults which may instead reflect differences in protein expression, turnover or release into saliva. Importantly, the age-dependent differences and age x sampling time interactions for both SIRT1 and AKT1 were retained when analysing non-normalised concentrations (Supplementary Table S1), indicating that these findings were not solely attributable to differences in total salivary protein content. Nevertheless, these findings identify age-associated differences in salivary proteins implicated in cellular metabolic regulation, although simultaneous salivary, circulating and skeletal muscle measurements are required to establish their physiological origins and relationship with intracellular signalling.

Collectively, these observations extend the conceptual framework established by our previous investigations of age dependent temporal transcriptional regulation in murine tissues (Wolff et al. 2023) towards exploratory biochemical phenotyping in humans. Although these findings cannot establish correspondence between tissue-specific molecular regulation and salivary protein concentrations, they provide a foundation for investigating non-invasive biomarkers of age dependent physiological responsiveness to exercise. However, several limitations should be acknowledged. The relatively small, predominantly male cohort may have limited statistical power to detect interactions and precluded investigation of sex-specific responses. Furthermore, none of the exploratory biomarker–functional associations remained significant following correction for multiple comparisons (Supplementary Table S2). Despite characterising habitual sleep behaviour and diurnal endocrine profiles, the absence of direct circadian phase measurements prevents differentiation between clock time, biological timing, and time since awakening. Similarly, the absence of time matched non-exercise control conditions limits attribution of temporal changes exclusively to exercise, whilst age-predicted maximal heart rate may not have ensured equivalent physiological stimuli. Despite total salivary protein normalisation, influences of salivary flow rate, oral health, and local protein secretion cannot be excluded. The poorly characterised physiological origins of salivary SIRT1 and AKT1 additionally preclude their interpretation as direct indices of intracellular signalling or systemic protein abundance. Larger, sex balanced investigations incorporating time matched controls and simultaneous salivary, circulating, and tissue-specific measurements are therefore warranted.

Establishing whether age- and timing-dependent acute exercise responses translate into differences in longer term physiological adaptation represents an important direction for chrono-exercise medicine. Future investigations should progress beyond fixed clock time comparisons towards exercise interventions informed by individual circadian phenotypes, integrating endogenous circadian phase, habitual behaviour, and molecular responsiveness. Validating salivary metabolic biomarkers may additionally facilitate non-invasive characterisation of individual exercise responsiveness, particularly in older populations, where altered temporal organisation and metabolic regulation may influence the efficacy of interventions targeting physical function and metabolic health.

In conclusion, time-of-day and ageing differentially influenced functional performance and salivary biochemical profiles before and after acute exercise. Whilst superior evening functional performance and morning–evening endocrine differences were evident in both age groups, older adults exhibited a distinct salivary biochemical profile characterised by higher IL-6 and lower SIRT1 and AKT1 concentrations, with age-dependent temporal responses evident for the latter two proteins. Although their physiological significance requires validation, salivary SIRT1 and AKT1 may represent novel, non-invasive biomarkers in exercise and ageing research. Finally, these findings suggest that the time-of-day associated with superior physical performance does not necessarily confer enhanced physiological responsiveness to exercise, highlighting the importance of considering both biological timing and ageing in the development of personalised exercise interventions.

## Supplementary Materials

The following supporting information can be downloaded at https://doi.org/10.6084/m9.figshare.35188885, Supplementary Table S1: Sensitivity analysis comparing protein-normalised and non-normalised salivary biomarker concentrations., and Supplementary Table S2: Exploratory associations between acute changes in salivary biomarker concentrations and functional performance.

## Author Contributions

Conceptualization, S.J.H.; methodology, S.J.H., I.J.T., R.P., A.R.C., A.S., Y.A., and S.B.; formal analysis, S.J.H.; investigation, S.J.H., I.J.T., R.P., A.S., Y.A., and S.B.; data curation, S.J.H., I.J.T., R.P., A.R.C., A.S., Y.A., and S.B.; writing—original draft preparation, S.J.H.; writing—review and editing, S.J.H., A.R.C.; visualization, S.J.H.; supervision, S.J.H. All authors have read and agreed to the published version of the manuscript.

## Funding

This research received no external funding.

## Institutional Review Board Statement

The study was conducted in accordance with the Declaration of Helsinki and approved by the Ethics Committee of the University of Lancashire (Approval: HEALTH 01264).

## Informed Consent Statement

Informed consent was obtained from all subjects involved in the study.

## Data Availability Statement

The data presented in this study are available on request from the corresponding author due to privacy or ethical restrictions.

## Acknowledgments

We would like to thank all those who participated in the study. Many thanks to all the MSc students who aided in the data collection process.

## Conflicts of Interest

The authors report no conflicts of interest. The authors are responsible for the content and writing of this article.

## Abbreviations

AKT: Protein kinase B
AKT1: Protein kinase B alpha
AM: Ante meridiem (morning)
BCA: Bicinchoninic acid
BDNF: Brain-derived neurotrophic factor
CMQ: Composite Morningness Questionnaire
ELISA: Enzyme-linked immunosorbent assay
HR: Heart rate
HRmax: Maximal heart rate
IL-6: Interleukin-6
NAD^+^: Oxidised nicotinamide adenine dinucleotide
PI3K: Phosphoinositide 3-kinase
PM: Post meridiem (evening)
RPE: Rating of perceived exertion
SD: Standard deviation
SEM: Standard error of the mean
SIRT1: Sirtuin 1

## Notes

https://doi.org/10.6084/m9.figshare.35188885

### Competing Interest Statement

The authors have declared no competing interest.

## References

Albalak, Gali, Raymond Noordam, Marjan van der Elst, et al. 2026. “The Effect of Physical Activity Timing on Insomnia and Sleep Quality: A Randomized Cross-over Trial in Older Adults.” Sleep Medicine, October, 109332. 10.1016/j.sleep.2026.109332.

Allada, Ravi, and Joseph Bass. 2021. “Circadian Mechanisms in Medicine.” New England Journal of Medicine 384 (6): 550–61. 10.1056/nejmra1802337.

Araújo Leite, Patrício Lopes de, Larissa Alves Maciel, Rita Cristine Barboza Patricio, et al. 2026. “Sirtuin 1 as an Emerging Exerkine in the Aging Process: Unveiling Its Multifaceted Biological Roles.” In Biogerontology, vol. 27. no. 3. Preprint, Springer Science and Business Media B.V., June 1. 10.1007/s10522-026-10442-z.

Babaei, Parvin, Arsalan Damirchi, Bahram Soltani Tehrani, Yazgaldi Nazari, Reyhaneh Sariri, and Rastegar Hoseini. 2016. Effect of Exercise Training on Saliva Brain Derived Neurotrophic Factor, Catalase and Vitamin c. http://mjiri.iums.ac.ir.

Barros, Oriana, Vito G. D’Agostino, Lucio Lara Santos, Rui Vitorino, and Rita Ferreira. 2024. “Shaping the Future of Oral Cancer Diagnosis: Advances in Salivary Proteomics.” In Expert Review of Proteomics, vol. 21. no. 4. Preprint, Taylor and Francis Ltd. 10.1080/14789450.2024.2343585.

Benloucif, Susan, Helen J. Burgess, Elizabeth B. Klerman, et al. 2008. “Measuring Melatonin in Humans.” In Journal of Clinical Sleep Medicine, vol. 4. no. 1.

Bohannon, Richard W. 2019. “Grip Strength: An Indispensable Biomarker for Older Adults.” In Clinical Interventions in Aging, vol. 14. Preprint, Dove Medical Press Ltd. 10.2147/CIA.S194543.

Borg. 1982. “Psychophysical Bases of Perceived Exertion.” Medicine and Science in Sports and Exercise 14: 377–81.

Bruggisser, Fabienne, Raphael Knaier, Ralf Roth, Wei Wang, Jingyi Qian, and Frank A. J. L. Scheer. 2023. “Best Time of Day for Strength and Endurance Training to Improve Health and Performance? A Systematic Review with Meta-Analysis.” In Sports Medicine - Open, vol. 9. no. 1. Preprint, Springer Science and Business Media Deutschland GmbH, December 1. 10.1186/s40798-023-00577-5.

Chiappin, Silvia, Giorgia Antonelli, Rosalba Gatti, and Elio F. De Palo. 2007. “Saliva Specimen: A New Laboratory Tool for Diagnostic and Basic Investigation.” In Clinica Chimica Acta, vol. 383. nos. 1– 2. Preprint, August. 10.1016/j.cca.2007.04.011.

Constantin, Vlad, Ionut Luchian, Ancuta Goriuc, et al. 2025. “Salivary Biomarkers Identification: Advances in Standard and Emerging Technologies.” In Oral — Health, Diseases, Therapies, and Technologies, vol. 5. no. 2. Preprint, Multidisciplinary Digital Publishing Institute (MDPI), June 1. 10.3390/oral5020026.

Covarrubias, Anthony J., Rosalba Perrone, Alessia Grozio, and Eric Verdin. 2021. “NAD+ Metabolism and Its Roles in Cellular Processes during Ageing.” In Nature Reviews Molecular Cell Biology, vol. 22. no. 2. Preprint, Nature Research, February 1. 10.1038/s41580-020-00313-x.

Cruz-Jentoft, Alfonso J., Gülistan Bahat, Jürgen Bauer, et al. 2019. “Sarcopenia: Revised European Consensus on Definition and Diagnosis.” In Age and Ageing, vol. 48. no. 1. Preprint, Oxford University Press, January 1. 10.1093/ageing/afy169.

Cuevas-Córdoba, Betzaida, and Juan Santiago-García. 2014. “Saliva: A Fluid of Study for OMICS.” In OMICS A Journal of Integrative Biology, vol. 18. no. 2. Preprint, February 1. 10.1089/omi.2013.0064.

Cullen, T., A. W. Thomas, R. Webb, and M. G. Hughes. 2015. “The Relationship between Interleukin-6 in Saliva, Venous and Capillary Plasma, at Rest and in Response to Exercise.” Cytokine 71 (2): 397–400. 10.1016/j.cyto.2014.10.011.

Dighriri, Anas, Hannah Lithgow, Brendan Gabriel, et al. 2026. “The Impact of the Time of Day on Muscle and Metabolic Responses to Resistance Exercise in Healthy Adults: A Randomised Controlled Trial.” Experimental Physiology 111 (3): 1109–19. 10.1113/EP093020.

Dighriri, Anas, Maha Timraz, Nur Dania Rosaini, et al. 2024. “The Impact of the Time of Day on Metabolic Responses to Exercise in Adults: A Systematic and Meta-Analysis Review.” In Chronobiology International, vol. 41. no. 11. Preprint, Taylor and Francis Ltd. 10.1080/07420528.2024.2419867.

Duffy, Jeanne F., Kirsi Marja Zitting, and Evan D. Chinoy. 2015. “Aging and Circadian Rhythms.” In Sleep Medicine Clinics, vol. 10. no. 4. Preprint, W.B. Saunders, December 1. 10.1016/j.jsmc.2015.08.002.

Elliott-Sale, Kirsty J., Clare L. Minahan, Xanne A. K. Janse de Jonge, et al. 2021. “Methodological Considerations for Studies in Sport and Exercise Science with Women as Participants: A Working Guide for Standards of Practice for Research on Women.” Sports Medicine 51 (5): 843–61. 10.1007/s40279-021-01435-8.

Ezagouri, Saar, Ziv Zwighaft, Jonathan Sobel, et al. 2019. “Physiological and Molecular Dissection of Daily Variance in Exercise Capacity.” Cell Metabolism 30 (1): 78–91.e4. 10.1016/j.cmet.2019.03.012.

Ferrucci, Luigi, and Elisa Fabbri. 2018. “Inflammageing: Chronic Inflammation in Ageing, Cardiovascular Disease, and Frailty.” In Nature Reviews Cardiology, vol. 15. no. 9. Preprint, Nature Publishing Group, September 1. 10.1038/s41569-018-0064-2.

Fry, Christopher S., Micah J. Drummond, Erin L. Glynn, et al. 2011. “Aging Impairs Contraction-Induced Human Skeletal Muscle mTORC1 Signaling and Protein Synthesis.” Skeletal Muscle 1 (1). 10.1186/2044-5040-1-11.

Grgic, Jozo. 2026. “Power of the Clock: Is Time of Day Associated with Handgrip Strength and Gait Speed? Analysis of Data from 10,000 Participants.” Journal of Science and Medicine in Sport 29 (5): 550–52. 10.1016/j.jsams.2025.11.016.

Gurd, Brendon J., Christopher G. R. Perry, George J. F. Heigenhauser, Lawrence L. Spriet, and Arend Bonen. 2010. “High-Intensity Interval Training Increases SIRT1 Activity in Human Skeletal Muscle.” Applied Physiology, Nutrition, and Metabolism = Physiologie Appliquée, Nutrition et Métabolisme 35 (3): 350–57. 10.1139/H10-030.

Haghayegh, Shahab, Sepideh Khoshnevis, Michael H. Smolensky, Kenneth R. Diller, and Richard J. Castriotta. 2019. “Accuracy of Wristband Fitbit Models in Assessing Sleep: Systematic Review and Meta-Analysis.” In Journal of Medical Internet Research, vol. 21. no. 11. Preprint, JMIR Publications Inc., November 1. 10.2196/16273.

Heaney, Jennifer L. J., Anna C. Phillips, and Douglas Carroll. 2012. “Aging, Health Behaviors, and the Diurnal Rhythm and Awakening Response of Salivary Cortisol.” Experimental Aging Research 38 (3): 295–314. 10.1080/0361073X.2012.672134.

Hellhammer, Dirk H., Stefan Wüst, and Brigitte M. Kudielka. 2009. “Salivary Cortisol as a Biomarker in Stress Research.” Psychoneuroendocrinology 34 (2): 163–71. 10.1016/j.psyneuen.2008.10.026.

Hesketh, Stuart J. 2026. “Chrono-Exercise Medicine: Why Biological Timing Matters for Human Health.” Biomedicines 14 (7). 10.3390/biomedicines14071601.

Hesketh, Stuart J., and Karyn A. Esser. 2024. “The Clockwork of Champions: Influence of Circadian Biology on Exercise Performance.” In Free Radical Biology and Medicine, vol. 224. Preprint, Elsevier Inc., November 1. 10.1016/j.freeradbiomed.2024.08.020.

Hesketh, Stuart J., Kazi D. Jahan, Mariam S. Luvna, Rojan Pakka, Subash Sing Lo, and Ismat J. Talukder. 2026. “Time-of-Day Variation in Knee Extensor Strength and Fatigue Is Associated With Circadian Phenotype in Healthy Young Adults.” Journal of Biological Rhythms, ahead of print. 10.1177/07487304261491813.

Hesketh, Stuart J., Kazi D. Jahan, Mariam S. Luvna, Rojan Pakka, Subash Sing Lo, and Ismat J. Talukder. 2026. “Time-of-Day Variation in Endurance and Strength Performance, and Physiological State across the Waking Day.” Chronobiology International The Journal of Biological and Medical Rhythm Research, ahead of print. 10.1080/07420528.2026.2730559.

Izquierdo, Mikel, R. A. Merchant, J. E. Morley, et al. 2021. “International Exercise Recommendations in Older Adults (ICFSR): Expert Consensus Guidelines.” Journal of Nutrition, Health and Aging 25 (7): 824–53. 10.1007/s12603-021-1665-8.

Janssen, Ian, Julie E. Campbell, Samah Zahran, Travis J. Saunders, Jennifer R. Tomasone, and Jean Philippe Chaput. 2022. “Timing of Physical Activity within the 24-Hour Day And_its_influence:On_health: _a_systematic_review.” Health Promotion and Chronic Disease Prevention in Canada 42 (4): 129–38. 10.24095/hpcdp.42.4.02.

Jones, C. Jessie, and Roberta E. Rikli, and William C. Beam. 1999. “A 30-s Chair-Stand Test as a Measure of Lower Body Strength in Community-Residing Older Adults.” Research Quarterly for Exercise and Sport 70 (2).

Juan, Ciara Gallardo, Kyle B. Matchett, and Gareth W. Davison. 2023. “A Systematic Review and Meta-Analysis of the SIRT1 Response to Exercise.” Scientific Reports 13 (1). 10.1038/s41598-023-38843-x.

Kennaway, David J. 2024. “The Appropriate and Inappropriate Uses of Saliva Melatonin Measurements.” In Chronobiology International, vol. 41. no. 11. Preprint, Taylor and Francis Ltd. 10.1080/07420528.2024.2428197.

Kim, Hyeon Ki, Masayuki Konishi, Masaki Takahashi, et al. 2015. “Effects of Acute Endurance Exercise Performed in the Morning and Evening on Inflammatory Cytokine and Metabolic Hormone Responses.” PLoS ONE 10 (9). 10.1371/journal.pone.0137567.

Kim, Nahyun, Soonjo Ka, and Jonghoon Park. 2023. “Effects of Exercise Timing and Intensity on Physiological Circadian Rhythm and Sleep Quality: A Systematic Review.” In Physical Activity and Nutrition, vol. 27. no. 3. Preprint, Korean Society for Exercise Nutrition, September 1. 10.20463/pan.2023.0029.

Knaier, Raphael, Jingyi Qian, Ralf Roth, et al. 2022. “Diurnal Variation in Maximum Endurance and Maximum Strength Performance: A Systematic Review and Meta-Analysis.” Medicine and Science in Sports and Exercise 54 (1): 169–80. 10.1249/MSS.0000000000002773.

Kristiansen, Jonas Boritz, Kristian Vissing, and Jakob Lindberg Nielsen. 2026. “Age-Related Anabolic Resistance and Post-Absorptive Muscle Protein Synthesis: Integrative Evidence from a Systematic Review and Meta-Analysis.” In Frontiers in Physiology, vol. 17. Preprint, Frontiers Media SA, June 5. 10.3389/fphys.2026.1740284.

López-Otín, Carlos, Maria A. Blasco, Linda Partridge, Manuel Serrano, and Guido Kroemer. 2023. “Hallmarks of Aging: An Expanding Universe.” In Cell, vol. 186. no. 2. Preprint, Elsevier B.V., January 19. 10.1016/j.cell.2022.11.001.

Máderová, Denisa, Patrik Krumpolec, Lucia Slobodová, et al. 2019. “Acute and Regular Exercise Distinctly Modulate Serum, Plasma and Skeletal Muscle BDNF in the Elderly.” Neuropeptides 78 (December). 10.1016/j.npep.2019.101961.

Mancilla, Rodrigo, Bram Brouwers, Vera B. Schrauwen-Hinderling, Matthijs K. C. Hesselink, Joris Hoeks, and Patrick Schrauwen. 2021. “Exercise Training Elicits Superior Metabolic Effects When Performed in the Afternoon Compared to Morning in Metabolically Compromised Humans.” Physiological Reports 8 (24): 1–10. 10.14814/phy2.14669.

Manning, Brendan D., and Alex Toker. 2017. “AKT/PKB Signaling: Navigating the Network.” In Cell, vol. 169. no. 3. Preprint, Cell Press, April 20. 10.1016/j.cell.2017.04.001.

Marrin, K., B. Drust, W. Gregson, C. J. Morris, N. Chester, and G. Atkinson. 2011. “Diurnal Variation in the Salivary Melatonin Responses to Exercise: Relation to Exercise-Mediated Tachycardia.” European Journal of Applied Physiology 111 (11): 2707–14. 10.1007/s00421-011-1890-7.

Miller, Robert, Tobias Stalder, Marc Jarczok, et al. 2016. “The CIRCORT Database: Reference Ranges and Seasonal Changes in Diurnal Salivary Cortisol Derived from a Meta-Dataset Comprised of 15 Field Studies.” Psychoneuroendocrinology 73 (November): 16–23. 10.1016/j.psyneuen.2016.07.201.

Nakahata, Yasukazu, Milota Kaluzova, Benedetto Grimaldi, et al. 2008. “The NAD+-Dependent Deacetylase SIRT1 Modulates CLOCK-Mediated Chromatin Remodeling and Circadian Control.” Cell 134 (2): 329–40. 10.1016/j.cell.2008.07.002.

Navazesh, Mahvash. 1993. “Methods for Collecting Saliva.” Annals of the New York Academy of Sciences 694 (1): 72–77. 10.1111/j.1749-6632.1993.tb18343.x.

Neves, Rafael Santos, Marco Antônio Rabelo da Silva, Mônica A. C. de Rezende, Adriana Caldo-Silva, João Pinheiro, and Amândio M. C. Santos. 2023. “Salivary Markers Responses in the Post-Exercise and Recovery Period: A Systematic Review.” In Sports, vol. 11. no. 7. Preprint, Multidisciplinary Digital Publishing Institute (MDPI), July 1. 10.3390/sports11070137.

Panda, Satchidananda. 2016. “Circadian Physiology of Metabolism.” Science 354 (6315): 1008–15. 10.1126/science.aah4967.

Park, Ji-Eun, Eun Kyoung Ahn, Kyuhyun Yoon, and Jayeun Kim. 2024. “Performance of Fitbit Devices as Tools for Assessing Sleep Patterns and Associated Factors.” Journal of Sleep Medicine 21 (2): 59– 64. 10.13078/jsm.240010.

Pedersen, Bente K, and Mark A. Febbraio. 2008. Muscle as an Endocrine Organ: Focus on Muscle-Derived Interleukin-6. 10.1152/physrev.90100.2007.-Skeletal.

Pedersen, Bente Klarlund, and B. Saltin. 2015. “Exercise as Medicine - Evidence for Prescribing Exercise as Therapy in 26 Different Chronic Diseases.” Scandinavian Journal of Medicine and Science in Sports 25 (December): 1–72. 10.1111/sms.12581.

Plisky, Phillip J., Paul P Gorman, Robert J Butler, Kyle B Kiesel, Frank B Underwood, and Bryant Elkins. 2009. “The Reliability of an Instrumented Device for Measuring Components of the Star Excursion Balance Test.” N Am J Sports Phys Ther . 14.

Robergs, Robert A., and Roberto Landwehr. 2002. “JEPonline Journal of Exercise Physiologyonline Commentary THE SURPRISING HISTORY OF THE ‘HRmax=220-Age’ EQUATION.” An International Electronic Journal 5.

Sato, Shogo, Astrid Linde Basse, Milena Schönke, et al. 2019. “Time of Exercise Specifies the Impact on Muscle Metabolic Pathways and Systemic Energy Homeostasis.” Cell Metabolism 30 (1): 92–110.e4. 10.1016/j.cmet.2019.03.013.

Savikj, Mladen, Brendan M. Gabriel, Petter S. Alm, et al. 2019. “Afternoon Exercise Is More Efficacious than Morning Exercise at Improving Blood Glucose Levels in Individuals with Type 2 Diabetes: A Randomised Crossover Trial.” Diabetologia 62 (2): 233–37. 10.1007/s00125-018-4767-z.

Shahid, Azmeh, Kate Wilkinson, Shai Marcu, and Colin M. Shapiro. 2011. “Composite Morningness Questionnaire.” In STOP, THAT and One Hundred Other Sleep Scales. Springer New York. 10.1007/978-1-4419-9893-4_25.

Shohet, Kristi L., and R. Eric Landrum. 2001. “CAFFEINE CONSUMPTION QUESTIONNAIRE: A STANDARDIZED MEASURE FOR CAFFEINE CONSUMPTION IN UNDERGRADUATE STUDENTS ’.” In O Psychological Reports, vol. 89.

Singh, Akshay, Sanjida Ahmed, and Stuart J. Hesketh. 2026. “Circadian Phenotype Is Associated with Diurnal Variation in Human Exercise Performance.” European Journal of Applied Physiology, ahead of print, July 15. 10.1007/s00421-026-06352-0.

Sipe, Cody L., Kevin D. Ramey, Phil P. Plisky, and James D. Taylor. 2019. “Y-Balance Test: A Valid and Reliable Assessment in Older Adults.” Journal of Aging and Physical Activity 27 (5): 663–69. 10.1123/japa.2018-0330.

Stucky, Benjamin;., Ian;. Clark, Yasmine;. Azza, et al. 2021. “Validation of Fitbit Charge 2 Sleep and Heart Rate Estimates Against Polysomnographic Measures in Shift Workers: Naturalistic Study Rights / License: Creative Commons Attribution 4.0 International Validation of Fitbit Charge 2 Sleep and Heart Rate Estimates Against Polysomnographic Measures in Shift Workers: Naturalistic Study.” Journal of Medical Internet Research 23 (10). 10.3929/ethz-b-000511396.

Vanbruggen, Mitch D., Anthony C. Hackney, Robert G. Mcmurray, and Kristin S. Ondrak. 2011. “The Relationship Between Serum and Salivary Cortisol Levels in Response to Different Intensities of Exercise.” In International Journal of Sports Physiology and Performance, vol. 6.

Wolff, Christopher A., Miguel A. Gutierrez-Monreal, Lingsong Meng, et al. 2023. “Defining the Age-Dependent and Tissue-Specific Circadian Transcriptome in Male Mice.” Cell Reports 42 (1). 10.1016/j.celrep.2022.111982.

Youngstedt, Shawn D., Jeffrey A. Elliott, and Daniel F. Kripke. 2019. “Human Circadian Phase–Response Curves for Exercise.” Journal of Physiology 597 (8): 2253–68. 10.1113/JP276943.

Zhou, Jiang Ning, Rong Yu Liu, Joop Van Heerikhuize, Michel A. Hofman, and Dick F. Swaab. 2003. “Alterations in the Circadian Rhythm of Salivary Melatonin Begin during Middle-Age.” Journal of Pineal Research 34 (1): 11–16. 10.1034/j.1600-079X.2003.01897.x.

