## Supplementary Table S1 for "Biological timing and ageing differentially influence metabolic biomarkers and functional responses to acute exercise"

### Supplementary data file for manuscript: Hesketh et al. Biological timing and ageing differentially influence metabolic biomarkers and functional responses to acute exercise.

Supplementary Table S1. Sensitivity analysis comparing protein-normalised and non-normalised salivary biomarker concentrations.

| Biomarker | Model effect | df | Normalised $\chi^2$ | Normalised p | Non-normalised $\chi^2$ | Non-normalised p |
| --- | --- | --- | --- | --- | --- | --- |
| Cortisol | Age group | 1 | 0.867 | 0.352 | 90.642 | <0.001 |
| | Exercise timing | 1 | 244.700 | <0.001 | 2168.947 | <0.001 |
| | Sampling time | 2 | 16.441 | <0.001 | 163.794 | <0.001 |
| | Age × timing | 1 | 0.002 | 0.962 | 43.477 | <0.001 |
| | Age × sampling | 2 | 1.549 | 0.461 | 12.021 | 0.002 |
| | Timing × sampling | 2 | 0.306 | 0.858 | 0.055 | 0.973 |
| | Age × timing × sampling | 2 | 1.158 | 0.560 | 0.407 | 0.816 |
| Melatonin | Age group | 1 | 0.548 | 0.459 | 33.543 | <0.001 |
| | Exercise timing | 1 | 151.169 | <0.001 | 695.046 | <0.001 |
| | Sampling time | 2 | 32.253 | <0.001 | 147.734 | <0.001 |
| | Age × timing | 1 | 1.352 | 0.245 | 9.648 | 0.002 |
| | Age × sampling | 2 | 1.159 | 0.560 | 2.187 | 0.335 |
| | Timing × sampling | 2 | 7.815 | 0.020 | 41.971 | <0.001 |
| | Age × timing × sampling | 2 | 0.564 | 0.754 | 0.966 | 0.617 |
| BDNF | Age group | 1 | 1.774 | 0.183 | 0.100 | 0.752 |
| | Exercise timing | 1 | 0.541 | 0.462 | 0.799 | 0.371 |
| | Sampling time | 2 | 8.152 | 0.017 | 196.905 | <0.001 |
| | Age × timing | 1 | 0.658 | 0.417 | 0.001 | 0.975 |
| | Age × sampling | 2 | 0.254 | 0.881 | 4.057 | 0.132 |
| | Timing × sampling | 2 | 0.785 | 0.675 | 4.093 | 0.129 |
| | Age × timing × sampling | 2 | 0.716 | 0.699 | 0.515 | 0.773 |

| | | | | | | |
|---|---|---|---|---|---|---|
| IL-6 | Age group | 1 | 74.048 | <0.001 | 166.546 | <0.001 |
| | Exercise timing | 1 | 0.135 | 0.713 | 2.088 | 0.148 |
| | Sampling time | 2 | 33.702 | <0.001 | 677.445 | <0.001 |
| | Age × timing | 1 | 2.252 | 0.133 | 3.090 | 0.079 |
| | Age × sampling | 2 | 1.113 | 0.573 | 18.639 | <0.001 |
| | Timing × sampling | 2 | 1.180 | 0.554 | 3.234 | 0.199 |
| | Age × timing × sampling | 2 | 0.170 | 0.919 | 1.585 | 0.453 |
| SIRT1 | Age group | 1 | 56.263 | <0.001 | 183.857 | <0.001 |
| | Exercise timing | 1 | 0.047 | 0.828 | 1.435 | 0.231 |
| | Sampling time | 2 | 24.236 | <0.001 | 321.142 | <0.001 |
| | Age × timing | 1 | 0.598 | 0.439 | 1.490 | 0.222 |
| | Age × sampling | 2 | 9.782 | 0.008 | 112.037 | <0.001 |
| | Timing × sampling | 2 | 0.208 | 0.901 | 0.042 | 0.979 |
| | Age × timing × sampling | 2 | 1.178 | 0.555 | 5.906 | 0.052 |
| AKT1 | Age group | 1 | 89.631 | <0.001 | 98.052 | <0.001 |
| | Exercise timing | 1 | 0.010 | 0.919 | 0.605 | 0.437 |
| | Sampling time | 2 | 4.073 | 0.130 | 112.331 | <0.001 |
| | Age × timing | 1 | 0.623 | 0.430 | 0.008 | 0.929 |
| | Age × sampling | 2 | 7.662 | 0.022 | 135.026 | <0.001 |
| | Timing × sampling | 2 | 0.120 | 0.942 | 0.338 | 0.845 |
| | Age × timing × sampling | 2 | 0.378 | 0.828 | 0.002 | 0.999 |

Separate linear mixed-effects models were fitted for each biomarker using concentrations normalised to total salivary protein content or non-normalised concentrations expressed per unit volume. Models included age group, exercise timing, sampling time and all interaction terms as fixed effects, with participant identity included as a random intercept. Models were fitted using restricted maximum likelihood estimation with sum-to-zero contrast coding. Statistical significance was assessed using Type III Wald $\chi^2$ tests. All analyses included 126 saliva samples from 21 participants (young, $n = 12$; older, $n = 9$). Statistically significant effects ($p < 0.05$). Reported p values are nominal, without additional multiplicity adjustment across biomarkers or model effects. Abbreviations: df, degrees of freedom; BDNF, brain-derived neurotrophic factor; IL-6, interleukin-6; SIRT1, sirtuin 1; AKT1, protein kinase B alpha.

**Supplementary Table S2. Exploratory associations between acute changes in salivary biomarker concentrations and functional performance.**

| Biomarker | Functional outcome | $\beta$ | 95% CI | p | FDR p |
|---|---|---|---|---|---|
| Cortisol | Sit-to-stand | 0.320 | 0.020, 0.620 | 0.036 | 0.164 |
| Cortisol | Handgrip | −0.0033 | −0.0094, 0.0029 | 0.295 | 0.357 |
| Cortisol | Y-balance | −0.493 | −0.847, −0.139 | 0.006 | 0.113 |
| Melatonin | Sit-to-stand | 0.233 | −0.107, 0.573 | 0.179 | 0.339 |
| Melatonin | Handgrip | −0.0039 | −0.0103, 0.0026 | 0.240 | 0.357 |
| Melatonin | Y-balance | −0.234 | −0.645, 0.176 | 0.263 | 0.357 |
| BDNF | Sit-to-stand | 0.270 | −0.025, 0.564 | 0.072 | 0.217 |
| BDNF | Handgrip | −0.0037 | −0.0099, 0.0025 | 0.239 | 0.357 |
| BDNF | Y-balance | −0.360 | −0.736, 0.015 | 0.060 | 0.216 |
| IL-6 | Sit-to-stand | 0.200 | −0.098, 0.497 | 0.188 | 0.339 |
| IL-6 | Handgrip | −0.0016 | −0.0077, 0.0044 | 0.594 | 0.594 |
| IL-6 | Y-balance | −0.380 | −0.731, −0.029 | 0.034 | 0.164 |
| SIRT1 | Sit-to-stand | 0.244 | −0.091, 0.579 | 0.154 | 0.339 |
| SIRT1 | Handgrip | −0.0038 | −0.0109, 0.0033 | 0.297 | 0.357 |
| SIRT1 | Y-balance | −0.498 | −0.935, −0.061 | 0.026 | 0.164 |
| AKT1 | Sit-to-stand | 0.281 | −0.057, 0.619 | 0.104 | 0.266 |
| AKT1 | Handgrip | −0.0021 | −0.0091, 0.0049 | 0.552 | 0.584 |
| AKT1 | Y-balance | −0.178 | −0.620, 0.264 | 0.430 | 0.484 |

Changes in protein normalised salivary biomarker concentrations and functional performance were calculated as immediate post-exercise minus pre-exercise values. Separate linear mixed-effects models were fitted for each biomarker–functional outcome combination, including age group and exercise timing as fixed-effect covariates and participant identity as a random intercept. Biomarker change scores were standardised prior to model fitting. Regression coefficients ($\beta$) therefore represent the estimated change in functional performance, in its original measurement units, associated with a one-standard-deviation increase in biomarker change. Confidence intervals are nominal 95 % Wald confidence intervals. P values were adjusted for multiple comparisons using the Benjamini–Hochberg false discovery rate procedure across all 18 associations. Nominal statistical significance ($p < 0.05$). All analyses included 42 observations from 21 participants. No associations remained statistically significant following FDR correction.
